# Intramuscular Histone Deacetylase Inhibition Modifies Quadriceps Remodeling and Functional Recovery Following Anterior Cruciate Ligament Injury

**DOI:** 10.64898/2026.12.20.775613

**Authors:** Kanita Hrustanovic, Katie Sikes, Kelly Santangelo, Soham Ghosh

## Abstract

Anterior cruciate ligament (ACL) injury alters the mechanical and biochemical environment of quadriceps muscle, yet the biological response of the muscle and its susceptibility to pharmacological modulation remain incompletely understood. Here, we investigated whether intramuscular administration of the broad-spectrum histone deacetylase (HDAC) inhibitor trichostatin A (TSA) modifies early quadriceps remodeling following non-invasive ACL rupture in mice. TSA-treated mice exhibited reduced injured-limb offloading at selected time points, greater spontaneous activity at two weeks, and lower histopathological scores for quadriceps fibrosis and tibial enthesophyte formation. Bulk RNA sequencing of quadriceps revealed that ACL injury induced inflammatory, proliferative, and muscle regeneration-associated transcriptional programs, together with a prominent extracellular matrix and ossification-associated program and reduced lipid-associated gene expression. Exploratory analysis accounting for inter-animal variability in the transcriptional injury response suggested that TSA preferentially attenuated fibro-osteogenic and proliferative programs while increasing lipid/adipocyte-associated gene expression. These transcriptional changes were accompanied by the appearance of adipocyte-like structures within TSA-treated muscle. Computational deconvolution and reference-atlas-based lineage assignment implicated muscle-resident stromal populations, particularly fibro-adipogenic progenitors, in the injury-associated transcriptional response. Furthermore, improved limb loading did not necessarily coincide with normalization of quadriceps transcriptional profiles. Together, these findings suggest that the biological response of quadriceps muscle to ACL injury extends beyond conventional muscle atrophy and involves stromal-associated remodeling that may be amenable to pharmacological modification. Understanding the regulation of this remodeling response may provide new opportunities for muscle-directed interventions that complement existing rehabilitation strategies following joint injury.

## INTRODUCTION

Anterior cruciate ligament (ACL) rupture is a common traumatic knee injury that disproportionately affects young, physically active individuals. A substantial proportion of individuals with ACL injury develop post-traumatic osteoarthritis (PTOA) in the following years, including those who undergo surgical reconstruction^1–3^. Although ACL reconstruction restores joint stability and rehabilitation improves function, neither intervention eliminates the long-term risk of PTOA. The knee functions as an integrated musculoskeletal system in which muscle, tendon, ligament, cartilage, synovium, and bone interact through mechanical and biochemical signaling. Therefore, an injury to one component of this system can alter the mechanical and biological environments of the other tissues. While much of the research on PTOA has focused on pathological changes within the joint, the biological response of surrounding skeletal muscle to joint injury and its potential contribution to long-term joint health warrant further investigation.

Quadriceps weakness is a hallmark of ACL injury and can persist despite surgical reconstruction and rehabilitation. Arthrogenic muscle inhibition (AMI), a neurally mediated inability to fully activate the muscles surrounding an injured joint, contributes to early quadriceps weakness, altered gait, and reduced loading of the injured limb^4,5^. Given the role of the quadriceps in knee stabilization, shock absorption, and load distribution, persistent deficits in quadriceps function may contribute to alterations in joint mechanics and subsequent joint degeneration^6,7^. However, longitudinal clinical studies have not consistently identified quadriceps weakness as an independent predictor of osteoarthritis following ACL reconstruction^2^. Importantly, changes in quadriceps muscle following ACL injury extend beyond deficits in neuromuscular activation and loss of muscle mass. Alterations in myofiber morphology, extracellular matrix (ECM) composition, fibrogenic cell populations, and muscle quality have been reported following ACL injury^8,9^. Recent studies have also identified changes in myonuclear epigenetic and transcriptional profiles and implicated cellular senescence in muscle and joint pathology following ACL injury^10,11^. These studies suggest that the epigenetic state of the quadriceps, in addition to its contractile function, may be relevant to functional recovery and joint health. However, the extent to which the early remodeling response of quadriceps muscle can be pharmacologically modified following ACL injury remains incompletely understood.

Skeletal muscle is a mechanically adaptive tissue in which changes in mechanical loading regulate cellular structure, metabolism, and gene expression. Mechanical forces transmitted through the cytoskeleton to the nucleus influence nuclear deformation, chromatin organization, and transcriptional regulation^12^. In our recent work, we demonstrated the role of a mechanosensitive nuclear envelope protein Lamin A/C in coordinating nuclear mechanics, chromatin architecture, and transcriptional homeostasis in skeletal muscle *in vivo*^13^. Following ACL rupture, changes in neuromuscular activation and limb loading, together with injury-associated biochemical signals, may therefore influence the transcriptional state of quadriceps muscle. Histone deacetylases (HDACs), which regulate the acetylation of histones and other cellular proteins, participate in several pathways involved in skeletal muscle adaptation and remodeling. In particular, HDAC-dependent transcriptional regulation has been implicated in muscle atrophy following denervation^14^, and pharmacological inhibition of HDACs has been shown to partially attenuate skeletal muscle atrophy induced by mechanical unloading^15^. In our recent study using a mouse model of hindlimb unloading, treatment with the broad-spectrum HDAC inhibitor trichostatin A (TSA) attenuated unloading-associated changes in chromatin organization, transcriptional profiles, and locomotor activity^16^. Interestingly, the effects of HDAC inhibition in skeletal muscle are not restricted to myofibers. HDAC inhibition has been shown to regulate the functional phenotype of fibro-adipogenic progenitors (FAPs), a population of muscle-resident stromal cells that participates in muscle regeneration and can contribute to fibrosis and intramuscular fat accumulation under pathological conditions^17,18^. TSA treatment has also been shown to modify FAP differentiation and reduce fatty infiltration of skeletal muscle following rotator cuff tendon injury in mice^19^. Together, these studies provide a rationale for investigating whether HDAC inhibition can modify the structural and transcriptional remodeling of quadriceps muscle following ACL rupture, when the muscle experiences an altered mechanical and biochemical environment despite not being the primary site of injury.

In this study, we hypothesized that ACL rupture induces maladaptive structural and transcriptional remodeling in quadriceps muscle and that pharmacological inhibition of HDACs modifies this remodeling response and improves post-injury functional recovery. To test this hypothesis, we used our previously established non-invasive mechanical ACL rupture model in mice^20,21^. We administered TSA primarily using the intramuscular route into the quadriceps of the injured limb, and through the subcutaneous route in a limited cohort of experiments during the early post-injury period. We evaluated longitudinal changes in hindlimb weight bearing and spontaneous mobility, potential systemic effects of repeated TSA administration, and histopathological changes in the knee joint and quadriceps muscle over a two-week experimental period. We further performed bulk RNA sequencing, gene expression and pathway analyses, and computational cell-type deconvolution to characterize the transcriptional programs associated with ACL injury and TSA treatment, investigate their potential cellular origins, and examine their relationships with functional recovery.

## MATERIALS AND METHODS

### Animal care and study approval

All animal studies were conducted in accordance with protocols approved by the Institutional Animal Care and Use Committee (IACUC) at Colorado State University. Sixteen-week-old female C57BL/6J mice were purchased from The Jackson Laboratory (Bar Harbor, ME, USA) and acclimated to the vivarium for seven days before the experiments. Although male mice develop more severe joint pathology in the injury model we used, female mice exhibit a robust early molecular response following ACL rupture^21^, making them appropriate for investigating early post-injury remodeling. Animals were housed in groups of three to five per cage in a pathogen-free animal care facility maintained at 22-24 °C under a 12-hour light/dark cycle. Mice were housed in solid-bottom cages with corncob bedding and provided unrestricted access to standard rodent chow and water.

### Experimental design and animal groups

Mice were randomly assigned before injury to one of five experimental groups: (1) uninjured controls (Uninjured), (2) ACL rupture with intramuscular injection of vehicle containing dimethyl sulfoxide (DMSO) (Injured Vehicle (IM)), (3) ACL rupture with intramuscular injection of Trichostatin A (Injured TSA (IM)), (4) ACL rupture with subcutaneous injection of vehicle (Injured Vehicle (SQ)), and (5) ACL rupture with subcutaneous injection of Trichostatin A (Injured TSA (SQ)).

The primary experimental groups consisted of seven mice per group (Uninjured, Injured Vehicle (IM), and Injured TSA (IM)), while the exploratory subcutaneous treatment groups consisted of three mice per group. Static weight bearing, open-field behavior, and body weight were assessed before injury and longitudinally over the two-week experimental period. For the intramuscular treatment groups, post-injury assessments were performed on days 3, 7, 10, and 13. Vehicle or TSA injections were administered immediately following ACL rupture on day 1 and subsequently on days 3, 7, and 10. Mice were euthanized on day 14 for serum biochemical analysis, gross morphological assessment of the hindlimbs, histological assessment of the knee joint and quadriceps, and quadriceps transcriptomic analysis (Fig. 1D). Sample sizes for individual outcome measures are indicated in the corresponding figure captions.

**Figure 1.**
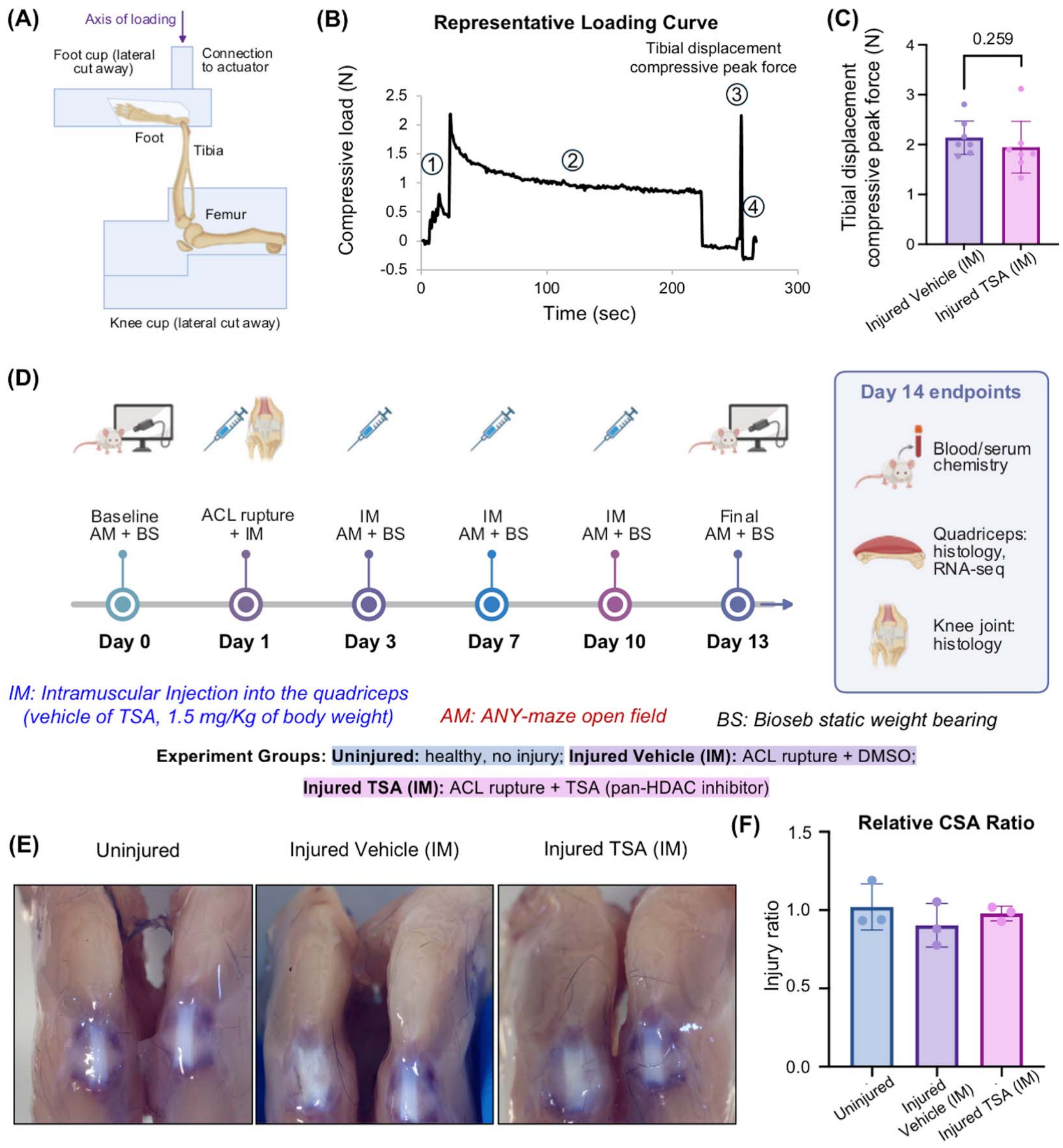
Experimental design and non-invasive ACL rupture model. **(A)** Schematic of the non-invasive ACL rupture fixture. The right hindlimb is positioned with the knee and foot in custom built cups, and compressive loading is applied through the foot along the tibial axis. **(B)** Representative loading curve during ACL rupture. Numbered phases indicate (1) manual preload, (2) preconditioning, (3) tibial displacement with rapid compressive loading to peak force, and (4) post-injury displacement. The abrupt decrease in load following peak force corresponds to ACL rupture. **(C)** Peak compressive force required to produce ACL rupture in animals subsequently assigned to Injured Vehicle (IM) or Injured TSA (IM) groups. Bars show mean ± SD and points represent individual animals (n = 7/group); two-tailed Mann-Whitney U test. IM, intramuscular; TSA, trichostatin A. **(D)** Design of experiment timeline. Baseline ANY-maze (AM) and Bioseb static weight-bearing (BS) measurements were obtained before injury. ACL rupture and the first intramuscular quadriceps injection of vehicle or TSA (1.5 mg/kg) were performed on day 1. Injections and longitudinal functional measurements were repeated during the 14-day experiment, with terminal blood/serum chemistry, quadriceps histology and RNA sequencing, and knee-joint histology on tissues collected on day 14. Experimental groups were Uninjured, Injured Vehicle (IM), and Injured TSA (IM). **(E)** Representative gross images of the right and left hindlimbs at the terminal endpoint. **(F)** Relative quadriceps cross-sectional area (CSA), expressed as the injured-to-contralateral limb ratio in injured animals and normalized to body weight. Bars show mean ± SD and points represent individual animals (n = 3/group).

### Non-invasive ACL rupture

The right anterior cruciate ligament (ACL) was ruptured by non-invasive mechanical tibial displacement, as described previously^20,21^. Briefly, mice were anesthetized with inhaled isoflurane (1-3%), and the right hindlimb was positioned in a custom fixture mounted on a mechanical testing system (Fig. 1A) and a compressive load was applied along the longitudinal axis of the tibia.

The loading protocol consisted of a manual preload of 0.7 N, followed by mechanical preconditioning at a displacement of 0.4 mm for 200 cycles at 1 Hz using a sinusoidal waveform. Subsequently, a single rapid compressive displacement of 2.0 mm was applied using a square waveform to induce ACL rupture. Rupture was identified by an abrupt decrease in the measured compressive force during loading (Fig. 1B). The peak compressive force at rupture was recorded for each animal. Immediately following rupture, an additional tibial displacement test was performed at 0.4 mm displacement for one cycle at 1 Hz to confirm the loss of mechanical resistance associated with ACL rupture.

Sustained-release buprenorphine (1 mg/kg body weight), an opioid analgesic, was selected instead of a nonsteroidal anti-inflammatory drug to minimize direct pharmacological interference with inflammatory processes associated with joint injury. Buprenorphine was administered immediately after ACL rupture while rodents were still anesthetized. Uninjured control mice did not undergo anesthesia or mechanical loading.

### Trichostatin A treatment

Trichostatin A (TSA; T8552-5MG, MilliporeSigma), a broad-spectrum histone deacetylase (HDAC) inhibitor, was prepared in a vehicle containing. Mice received TSA at a dose of 1.5 mg TSA/kg body weight or an equivalent volume of vehicle on days 1, 3, 7, and 10, with the first injection administered following ACL rupture. Each injection consisted a total 500 µl volume consisting of 368 µl of DPBS, and the rest consisting vehicle, or the TSA mixed in vehicle. Intramuscular (IM) injections were administered directly into the quadriceps of the injured (right) hindlimb. Subcutaneous (SQ) injections were administered into the subcutaneous space at the scruff of the neck. Uninjured control mice did not receive injections.

### Static weight bearing

Hindlimb weight bearing was measured using a static weight-bearing apparatus (Bioseb; Fig. 2A) before injury and on days 3, 7, 10, and 13. Mice were positioned with each hindpaw resting on a separate force plate, allowing the load supported by each hindlimb to be recorded independently. Three measurements were obtained for each animal at each time point and averaged. Two pre-injury measurements collected on separate days were averaged to establish an individual baseline for each animal.

**Figure 2.**
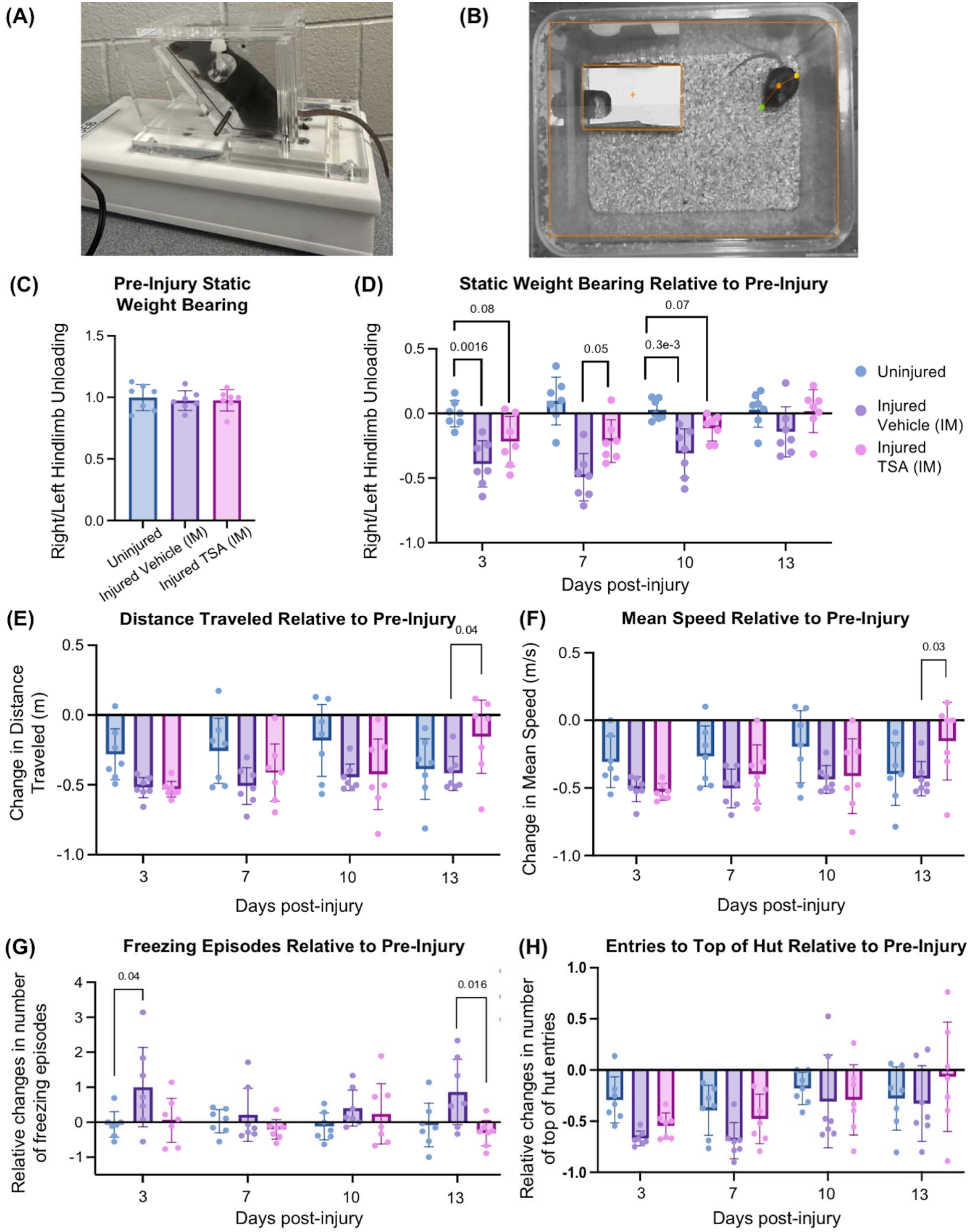
Longitudinal functional recovery following ACL rupture and IM TSA treatment. **(A)** Static weight-bearing apparatus used to measure load supported independently by each hindlimb. **(B)** ANY-maze open-field arena containing the elevated shelter used for behavioral tracking. **(C)** Pre-injury static weight bearing, expressed as the ratio of right-to-left hindlimb loading; a value of 1 indicates symmetric loading. **(D)** Static weight bearing on days 3, 7, 10, and 13 after injury, expressed as the change from each animal’s pre-injury right-to-left loading ratio. Negative values indicate unloading of the injured limb. **(E–H)** Open-field behavior after injury, expressed as change from each animal’s pre-injury value: **(E)** distance traveled, **(F)** mean speed, **(G)** freezing episodes, and **(H)** entries onto the top of the shelter. A value of 0 indicates no change from baseline. Groups were Uninjured, Injured Vehicle (IM), and Injured TSA (IM) (n = 7/group). Pre-injury group differences were assessed by Kruskal-Wallis testing with Dunn’s multiple-comparison test. Post-injury data were normalized to each animal’s pre-injury baseline. Bars show mean ± 95% confidence interval and points represent individual animals. Exact P values for displayed comparisons are shown above brackets.

Hindlimb weight bearing was expressed as the ratio of the load supported by the right hindlimb to that supported by the left hindlimb, with a ratio of 1 indicating symmetric weight bearing. Post-injury measurements were expressed as the change from each animal’s pre-injury loading ratio, with negative values indicating a shift in weight bearing away from the injured limb.

For comparison with quadriceps transcriptomic data from the same animals, weight bearing was expressed as the change in the right (injured)/left hindlimb loading ratio relative to pre-injury baseline, as in Fig. 2D (0 = no change; negative values = unloading of the injured limb). These values were averaged over each interval between measurement days and correlated with quadriceps transcriptional program scores (Spearman).

### Open-field mobility behavior

Spontaneous mobility and exploratory behavior were assessed by recording individual mice in their home cages containing a shelter (hut) and analyzing their movements using ANY-maze behavioral tracking software (Stoelting Co.; Fig. 2B). Animals were acclimated to the behavioral testing procedure for one week before the experiments. Each recording session lasted 10 minutes, and two pre-injury recording sessions conducted on separate days were averaged to establish an individual baseline for each animal.

For the IM treatment groups, recordings were repeated on days 3, 7, 10, and 13. For the exploratory SQ treatment groups, recordings were obtained on days 3, 7, 10, and 13. Behavioral parameters included total distance traveled, mean movement speed, freezing episodes, and the number of entries onto the top of the shelter. Rotational behavior was additionally assessed in the subcutaneous treatment groups.

For each behavioral parameter, post-injury measurements were expressed as the relative change from the corresponding pre-injury baseline, calculated as (post-injury value - baseline value)/baseline value, such that a value of 0 indicated no change from baseline. Behavioral testing was performed at the same time of day by the same handler, who was not blinded to the experimental groups.

### Body weight, serum chemistry, and gross morphology

Body weight was recorded before injury and longitudinally throughout the experimental period. At the terminal endpoint on day 14, mice were euthanized by cervical dislocation and blood collection through cardiac puncture. Serum biochemical analysis was performed by the clinical pathology service at the Colorado State University Veterinary Diagnostic Laboratory.

Serum biochemical measurements included markers associated with hepatic and renal function, metabolic activity, electrolyte balance, and muscle injury. These included alkaline phosphatase (ALP), alanine aminotransferase (ALT), aspartate aminotransferase (AST), albumin, globulin, total protein, total bilirubin, albumin-to-globulin ratio, blood urea nitrogen (BUN), creatinine, glucose, cholesterol, creatine kinase (CK), calcium, phosphorus, magnesium, sodium, potassium, chloride, bicarbonate, anion gap, and calculated osmolality.

Following euthanasia, the skin covering the hindlimbs was removed, and the gross morphology of the knees and thighs was documented photographically (Fig. 1E). Thigh cross-sectional area (CSA) was measured using a benchtop laser-based measurement system (Keyence LJ-X8080). Thigh CSA was calculated from as the ratio of the load in the right to the left hindlimb (Fig. 1F).

### Histology and histopathological assessment

Hindlimb tissues were fixed in 10% neutral-buffered formalin for 48-72 hours. Knee joints were subsequently decalcified in 5% ethylenediaminetetraacetic acid (EDTA) prepared in phosphate-buffered saline (PBS) for at least two to three weeks. Following fixation and decalcification, tissues were processed, embedded in paraffin, and sectioned at a thickness of 5 µm.

Sagittal sections of the knee joint were stained with toluidine blue and fast green to visualize cartilage and periarticular tissue morphology. Quadriceps sections were stained with hematoxylin and eosin (H&E) to evaluate muscle morphology and interstitial tissue remodeling. Quadriceps sections were imaged at 2×, 10×, and 20× objective magnification using a microscope (Olympus BX43). Representative histological images from three animals per group are presented.

Histopathological scoring of the knee joint and quadriceps was performed by a board-certified veterinary pathologist blinded to the experimental groups. Tibial enthesophyte formation and quadriceps fibrosis were assessed using semiquantitative histopathological scoring criteria. Given the limited number of animals available for histopathological assessment (n = 2-3 per group), scores were summarized descriptively.

### RNA isolation and sequencing

Quadriceps from the injured limb (or the right limb of un-injured controls) were collected on day 14 (n = 4/group, control and IM) and snap frozen. Tissues were dissociated, RNA was extracted, libraries were prepared and sequenced by Novogene to generate 150-bp paired-end reads. Between 15.7 and 30.7 million read pairs per sample were assigned to genes.

### Read processing and differential expression

Reads were trimmed and quality-filtered with fastp using default settings and aligned to the mouse genome (GRCm39, Ensembl release 110) with STAR using a splice-junction overhang of 149. Gene-level counts were obtained with STAR (--quantMode GeneCounts), using the unstranded count column.

Analyses were run in R (version 4.4.3). Lowly expressed genes were removed with edgeR filterByExpr, leaving 15,745 genes. Differential expression was tested with DESeq2 (version 1.46.0) using the design ∼ group for three comparisons: Injured Vehicle vs un-injured, Injured TSA vs un-injured, and Injured TSA vs Injured Vehicle. Log2 fold changes were shrunk with ashr. Genes with a Benjamini–Hochberg false discovery rate (FDR) < 0.05 and an absolute shrunken log2 fold change > 1 were called differentially expressed. Variance-stabilised counts were used for principal component analysis (500 most variable genes) and heatmaps.

### Clustering and enrichment analysis

Genes differentially expressed in at least one comparison were scaled to row z-scores and grouped into six clusters by k-means (50 random starts). Clusters were named from their Gene Ontology (GO) enrichment and marker genes. GO biological process over-representation was tested with clusterProfiler using all expressed genes as background, and terms with a Benjamini–Hochberg adjusted P < 0.05 were retained.

### Gene-set tests and curated modules

Curated gene modules (catabolic, HDAC/MEF2, neural and neuromuscular junction, fibrosis and fibro-adipogenic progenitor (FAP), regeneration, inflammation, and HDAC-inhibitor pharmacodynamic genes) and marker panels (FAP identity, FAP fibrogenic, osteo/chondrogenic transcription factors, bone morphogenetic protein targets, TGF-β targets, adipocyte, tendon) were tested with the self-contained rotation test fry (limma) on voom-transformed counts.

### Injury severity and severity-adjusted TSA effect

Because the transcriptional response to injury varied between mice, a per-mouse RNA severity score (*S*) was calculated as the mean z-score of 12 denervation-marker genes (*Chrng*, *Chrna1*, *Chrnd*, *Musk*, *Runx1*, *Gadd45a*, *Ncam1*, *Scn5a*, *Nrcam*, *Ampd3*, *Myog* and *Hdac4*):

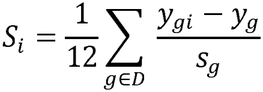

where *y_gi_* is the voom log_2_-CPM of gene *g* in mouse *i*,*y_g_* and *s_g_* are that gene’s mean and standard deviation across all 12 mice, and *D* is the set of denervation-marker genes. The two vehicle-treated mice with the highest scores are referred to as high-injury and the other two as low-injury.

To estimate the effect of TSA at matched severity, each gene was modelled in the injured mice only (n = 8):

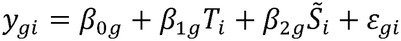

where *T_i_*= 1 for TSA-treated and 0 for vehicle-treated mice, *S̃_i_* is the severity score standardised across injured mice (mean 0, SD 1), and *β*_1*g*_ is the TSA effect (log_2_ fold change) at equal severity. Models were fitted with limma-voom using observation-level precision weights and sample-quality weights (voomWithQualityWeights), followed by empirical Bayes moderation. The 12 genes used to define severity were excluded from the results.

For genes in each cluster, the TSA effect was made direction-aware:

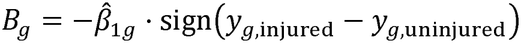

so that *B_g_*>0 indicates a shift toward uninjured levels. The injury direction was computed from all eight injured mice relative to uninjured mice. The fraction of genes with *B_g_*>0 was then calculated for each cluster, where 50% would be expected if TSA had no effect.

Candidate TSA-responsive genes were differentially expressed genes for which at least three of the four TSA-treated mice were closer to uninjured levels than the less affected of the two high-injury vehicle mice,*B_g_*>0, and the severity-adjusted TSA effect had an unadjusted P < 0.05. These criteria identify candidates; they do not control the false discovery rate. GO biological process over-representation was tested separately for injury-induced and injury-reduced candidates (clusterProfiler enrichGO, with all expressed genes as background and Benjamini-Hochberg adjustment).

### Cell-type deconvolution

Cell-type composition of bulk quadriceps RNA-seq was estimated by ν-support-vector regression deconvolution (CIBERSORT; Newman et al., 2015). Raw gene counts were converted to transcripts per million using exonic gene lengths (UCSC mm39 knownGene). A signature matrix was derived from a single-cell RNA-seq atlas of uninjured and notexin-injured mouse hindlimb muscle (De Micheli et al., 2020; GSE143437; 34,438 cells), whose annotated populations were grouped into 11 cell types. For each cell type, counts were summed per atlas sample to form pseudo-bulk replicates, and marker genes were selected with limma-voom (FDR < 0.01, at least two-fold above the next-highest cell type, mean ≥ 20 counts per million). Up to 130 markers per cell type were retained (21-130 per type; 964 genes in total), the number chosen to minimize the condition number of the matrix (25.6). Deconvolution used a linear kernel with ν = 0.25, 0.5 and 0.75, keeping the lowest-error fit; negative coefficients were set to zero and the remainder scaled to sum to one. Goodness of fit was tested with 500 permutations. Accuracy was assessed on 40 pseudo-mixtures of known composition built from 40% of atlas cells that were withheld from signature construction (Pearson r = 0.993 between true and estimated fractions). Estimated fractions represent shares of RNA, not cell numbers. The atlas does not contain adipocytes.

To assign differentially expressed genes to a cell lineage, expression in the atlas was averaged within lineage, and a gene was assigned to a lineage when that lineage accounted for at least half of its expression; otherwise, it was classed as shared, or as not detected when expression was below 5 counts per million in every cell type.

## RESULTS

### Initial ACL injury was comparable between Vehicle- and TSA-treated mice

The right anterior cruciate ligament (ACL) of female C57BL/6J mice were ruptured using non-invasive tibial displacement (Fig. 1A,B). Mice subsequently received intramuscular (IM) injections of Trichostatin A (TSA; 1.5 mg/kg) or vehicle into the quadriceps of the injured limb on days 1, 3, 7, and 10 (Fig. 1D). The peak compressive force required to produce ACL rupture was similar between mice assigned to the Injured Vehicle and Injured TSA groups (2.14 ± 0.36 N versus 1.95 ± 0.56 N, respectively; P = 0.259; Fig. 1C), indicating comparable initial mechanical injury between the treatment groups.

At the day 14 endpoint, gross appearance of the hindlimbs was similar among groups (Fig. 1E). Relative quadriceps cross-sectional area, expressed as the injured-to-contralateral limb ratio and normalized to body weight, did not differ significantly among Uninjured, Injured Vehicle, and Injured TSA mice, although the Injured Vehicle group showed a modest downward trend compared with the other groups (Fig. 1F).

### Intramuscular TSA treatment accelerated recovery of injured-limb loading and late spontaneous activity

Before ACL rupture, mice in all groups showed similar right-to-left hindlimb loading ratios (Fig. 2C) and comparable baseline open-field activity (Fig. S1D). Following injury, Vehicle-treated mice progressively shifted weight away from the injured limb, with the greatest unloading observed during the first week after rupture (Fig. 2D). TSA-treated mice also unloaded the injured limb, but the magnitude of unloading was consistently smaller than in Vehicle-treated mice across the post-injury measurements. By day 13, loading in the TSA-treated group had returned close to its pre-injury baseline, whereas Vehicle-treated mice continued to show residual unloading of the injured limb (Fig. 2D).

Open-field mobility behavior showed a similar divergence during the next 14 days (Fig. 2E-H). During the early post-injury period, distance traveled, mean speed, freezing behavior, and shelter-top entries were broadly reduced across injured mice. By day 13, however, TSA-treated mice traveled farther than Vehicle-treated mice (P = 0.04; Fig. 2E), moved at a higher mean speed (P = 0.03; Fig. 2F), and exhibited fewer freezing episodes (P = 0.016; Fig. 2G). Entries onto the top of the hut were variable and did not show a clear treatment-associated separation (Fig. 2H). Together, these findings indicate that local intramuscular TSA treatment was associated with faster reloading of injured-limb and improved spontaneous activity during the later phase of the 14-day observation period.

We also performed an exploratory experiment in which TSA or vehicle was administered subcutaneously at the same dose (n = 3/group). In contrast to IM delivery, the limited SQ cohort did not show an obvious separation between TSA- and Vehicle-treated mice in open-field mobility and load symmetry behavior across the post-injury period (Fig. S2). Because of the small sample size, these experiments were considered descriptive and were not subjected to inferential statistical testing.

### Repeated TSA administration produced no overt changes in body weight or measured serum biochemical parameters

To evaluate potential systemic effects of TSA administration, we assessed longitudinal body weight and terminal serum biochemical measures. Body weight remained broadly stable over the 14-day study period in Uninjured, Injured Vehicle (IM), and Injured TSA (IM) mice, with modest animal-to-animal fluctuations following ACL rupture but no consistent treatment-associated loss of body weight (Fig. S1A-C).

Serum collected at day 14 was analyzed for markers of hepatic and renal function, electrolyte balance, metabolism, and muscle injury (Fig. 3). Most measured parameters, including albumin, total protein, total bilirubin, alkaline phosphatase, blood urea nitrogen, creatinine, glucose, sodium, potassium, chloride, calcium, and calculated osmolality, were broadly similar across Uninjured, Vehicle-treated, and TSA-treated groups following either IM or SQ administration (Fig. 3A-D). Alanine aminotransferase (ALT) levels were low across groups, whereas aspartate aminotransferase (AST) and creatine kinase (CK) showed greater inter-animal variability, particularly in some injured animals, without a consistent increase associated with TSA treatment. Thus, under the conditions tested, repeated TSA administration was not associated with overt changes in body weight or a consistent adverse pattern in the measured serum biochemical parameters.

**Figure 3.**
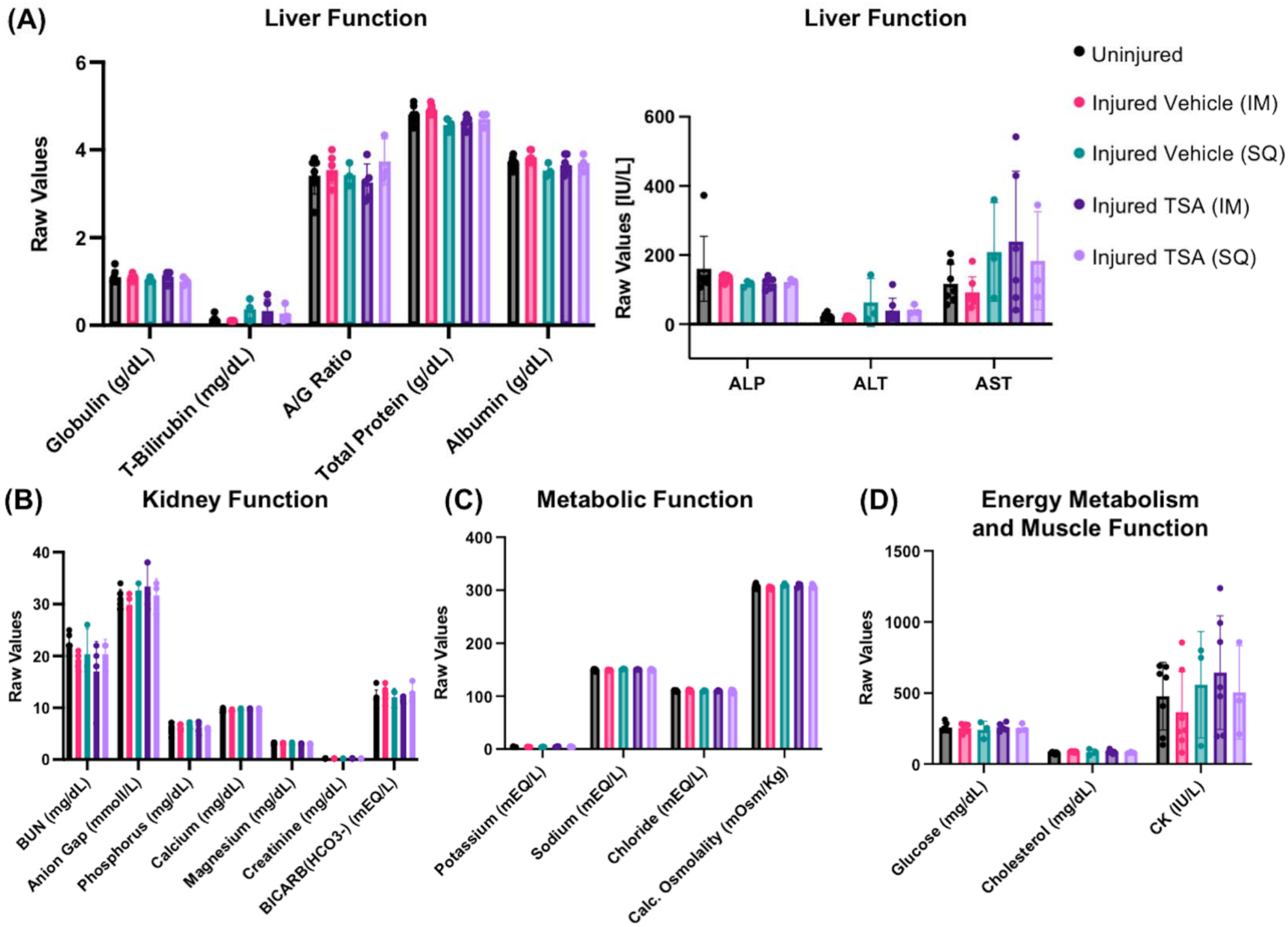
Serum chemistry following ACL rupture and TSA administration. Serum chemistry was assessed at day 14 in Uninjured animals (n = 7), Injured Vehicle (IM) animals (n = 7), Injured TSA (IM) animals (n = 6– 7), Injured Vehicle (SQ) animals (n = 3), and Injured TSA (SQ) animals (n = 3). IM, intramuscular; SQ, subcutaneous. Bars show mean ± SD and points represent individual animals. **(A)** Hepatic function-associated measurements, including globulin, total bilirubin, albumin-to-globulin ratio, total protein, albumin, alkaline phosphatase (ALP), alanine aminotransferase (ALT), and aspartate aminotransferase (AST). **(B)** Renal function associated measures and electrolytes, including blood urea nitrogen (BUN), anion gap, phosphorus, calcium, magnesium, creatinine, and bicarbonate. **(C)** Potassium, sodium, chloride, and calculated osmolality. **(D)** Glucose, cholesterol, and creatine kinase (CK).

### TSA treatment was associated with reduced early enthesophyte and fibrosis scores and an adipocyte-like quadriceps phenotype

14 days after ACL rupture, histological examination identified early periarticular remodeling in injured knees that was absent from Uninjured controls (Fig. 4A). Injured Vehicle joints showed prominent proteoglycan-rich ectopic tissue and bony outgrowth at the tibial joint margin, consistent with early enthesophyte/osteophyte formation. Similar outgrowths were present in TSA-treated joints but appeared less extensive in the representative sections (Fig. 4A). Blinded histopathological scoring likewise showed descriptively lower tibial enthesophyte scores in Injured TSA than in Injured Vehicle mice (Fig. 4B). Because only three animals per group were available for histopathological scoring, these comparisons were treated as qualitative rather than definitive evidence of joint protection.

**Figure 4.**
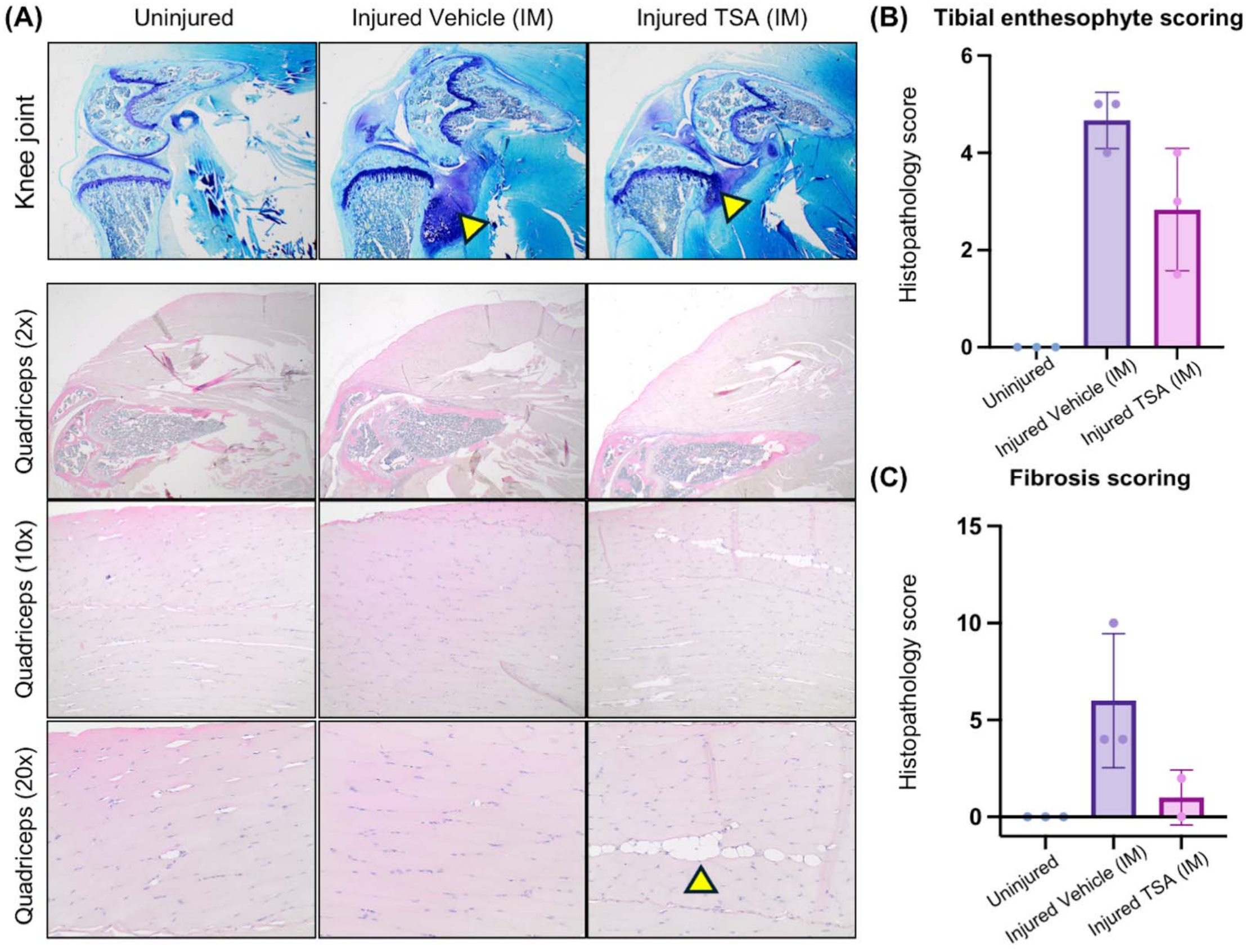
Histological changes in the knee joint and quadriceps after non-invasive ACL rupture. **(A)** Representative images of sagittal sections of tissues collected 14 days after ACL rupture from Uninjured, Injured Vehicle (IM), and Injured TSA (IM) animals. Knee joint sections were stained with toluidine blue and fast green; proteoglycan-rich cartilage appears purple. Arrowheads identify ectopic cartilage/bony outgrowth at the joint margin. Quadriceps sections were stained with hematoxylin and eosin (H&E) and are shown at 2×, 10×, and 20× objective magnification. Arrowheads in the TSA-treated quadriceps identify clusters of large unstained vacuolated cells morphologically consistent with intramuscular adipocytes. **(B)** Tibial enthesophyte histopathology score. **(C)** Quadriceps fibrosis histopathology score. Bars show mean ± SD and points represent individual animals (n = 3/group). Histopathology scores are presented descriptively without statistical analysis because of the small sample size.

Quadriceps histology also differed between the injured groups. Vehicle-treated quadriceps showed increased fibrosis scores relative to Uninjured muscle, whereas fibrosis scores were lower in TSA-treated muscle (Fig. 4C). Representative H&E sections from TSA-treated quadriceps additionally contained clusters of large, unstained vacuolated cells between myofibers that were morphologically consistent with intramuscular adipocytes (Fig. 4A). These structures were not prominent in Uninjured or Vehicle-treated quadriceps.

A similar qualitative pattern was observed in the exploratory SQ-treatment cohort (Fig. S3). Injured Vehicle (SQ) mice developed substantial tibial enthesophyte formation and quadriceps fibrosis, whereas both scores were descriptively lower in Injured TSA (SQ) mice (Fig. S3C-E). Adipocyte-like vacuoles were also visible in quadriceps sections from TSA-treated animals. However, because the SQ groups contained only two to three animals for these endpoints and did not show the clear functional separation observed after intramuscular administration, these findings were considered supportive rather than evidence of a route-dependent treatment effect.

Together, the histological findings suggested that TSA treatment altered the early tissue-remodeling response following ACL rupture, with reduced fibro-osseous pathology accompanied by the appearance of an adipocyte-like phenotype within the quadriceps. This observation motivated subsequent transcriptomic analyses to determine whether ACL injury and TSA treatment were associated with corresponding shifts in muscle remodeling programs.

### ACL injury activates immune, proliferative, and fibro-osteogenic transcriptional programs in the quadriceps

To investigate the molecular changes in quadriceps muscle following ACL rupture and the effects of TSA treatment, we performed bulk RNA sequencing of quadriceps collected at day 14 (n = 4 per group). RNA-seq library characteristics, including sequencing depth, number of detected genes, and normalization factors, were comparable across samples (Fig. S4A). Sample-to-sample correlation and principal component analysis (PCA) revealed considerable heterogeneity in the transcriptional response among injured mice (Fig. S4B-D). The first two principal components accounted for 46.1% and 32.1% of the total variance, respectively (Fig. 5A). While two vehicle-treated mice (V1 and V2) showed a pronounced separation from Uninjured mice along PC1, the other two vehicle-treated mice (V3 and V4) were transcriptionally closer to the Uninjured group. TSA-treated mice occupied a distinct but partially overlapping region of the PCA plot.

**Figure 5.**
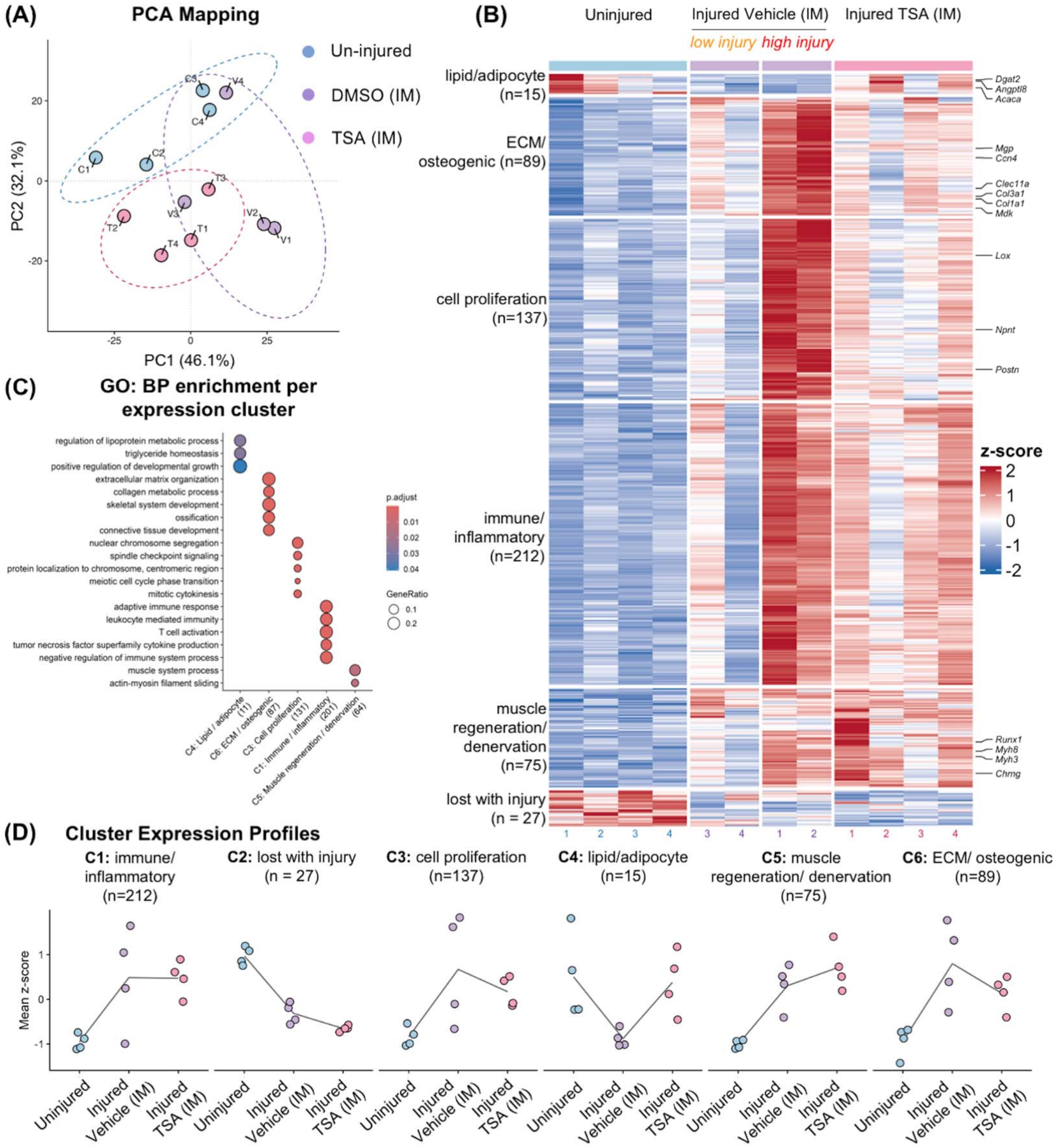
ACL rupture induces distinct immune, proliferative, fibro-osteogenic, and lipid-associated transcriptional programs in quadriceps muscle. Bulk RNA sequencing was performed on quadriceps collected 14 days after ACL rupture from Uninjured, Injured Vehicle (IM), and Injured TSA (IM) animals (n = 4/group). **(A)** Principal-component analysis of the 500 most variable genes using variance-stabilized counts. Each point represents one animal; dashed lines indicate 80% data ellipses. V1 and V2 identify the two vehicle-treated animals furthest from the Uninjured group along PC1, which accounted for 46.1% of total variance. **(B)** Heatmap of 555 genes differentially expressed in at least one comparison (Injured Vehicle versus Uninjured, Injured TSA versus Uninjured, or Injured TSA versus Injured Vehicle; DESeq2, FDR < 0.05 and |ashr-shrunken log2 fold change| > 1). Values are row z-scores. Genes were partitioned into six k-means clusters and annotated according to Gene Ontology enrichment and representative marker genes. Vehicle-treated samples are displayed according to transcriptional injury severity. **(C)** Gene Ontology biological-process enrichment for each expression cluster (clusterProfiler; all expressed genes used as background; Benjamini–Hochberg adjusted P < 0.05). Dot size indicates gene ratio and color indicates adjusted P value. Numbers in parentheses indicate genes with Entrez annotation. No significantly enriched biological processes were identified for the “lost with injury” cluster. **(D)** Mean z-score of the genes within each cluster for individual animals; lines connect group means. ECM: extracellular matrix; FDR: false discovery rate; GO: Gene Ontology.

Compared with Uninjured muscle, 508 genes were differentially expressed in Injured Vehicle muscle, of which 482 were upregulated and 26 were downregulated (FDR < 0.05 and absolute shrunken log2 fold change > 1; Fig. S4E, Fig. S5A). In comparison, 210 genes were differentially expressed in Injured TSA muscle relative to Uninjured muscle, including 191 upregulated and 19 downregulated genes. Of these, 163 genes were also differentially expressed in the Injured Vehicle group relative to Uninjured muscle. Despite the smaller number of differentially expressed genes in TSA-treated muscle relative to Uninjured muscle, the direct comparison between Injured TSA and Injured Vehicle identified only one gene, *Angptl8*, that met the differential-expression criteria, with higher expression in TSA-treated muscle (Fig. S5A-C). Substantial inter-animal variability was evident, particularly within the Injured Vehicle group.

To find coordinated transcriptional responses to injury and TSA, we used k-means clustering to sort the 555 genes that were differentially expressed in at least one pairwise comparison into six clusters by expression pattern (Fig. 5B). Gene Ontology (GO) biological-process enrichment and the expression of representative marker genes revealed four major transcriptional programs that were induced following injury: immune/inflammatory response (212 genes), cell proliferation (137 genes), extracellular matrix (ECM)/osteogenic remodeling (89 genes), and muscle regeneration/denervation (75 genes) (Fig. 5B-D). The immune/inflammatory program was enriched for processes associated with leukocyte-mediated immunity, T-cell activation, and cytokine production, whereas the cell proliferation program was enriched for processes associated with chromosome segregation and cell-cycle progression.

Interestingly, the ECM/osteogenic cluster was enriched not only for extracellular matrix organization and collagen metabolic processes but also for skeletal system development, connective tissue development, and ossification (Fig. 5C). This cluster included genes associated with ECM production and remodeling (*Col1a1*, *Col3a1*, and *Lox*) and genes associated with osteogenic processes (*Ccn4/Wisp1* and *Clec11a*). The muscle regeneration/denervation cluster included *Runx1*, *Myh3*, *Myh8*, and *Chrng*, consistent with transcriptional changes associated with muscle regeneration and altered neuromuscular activity.

Two additional gene clusters showed reduced expression following ACL injury. One consisted of 15 lipid/adipocyte-associated genes, including *Angptl8*, *Dgat2*, and *Acaca*, and was enriched for processes associated with lipoprotein metabolism and triglyceride homeostasis. The other consisted of 27 genes with reduced expression following injury but did not show significant enrichment for a specific GO biological process (Fig. 5B-D). Thus, the transcriptional response of quadriceps muscle following ACL rupture extended beyond muscle regeneration and inflammatory responses to include activation of ECM and ossification-associated programs and a concomitant reduction in lipid-associated gene expression.

### TSA treatment is associated with attenuation of fibro-osteogenic programs and retention of lipid/adipocyte-associated gene expression

Because vehicle-treated mice varied in how strongly they responded to injury, we asked whether TSA’s effects on gene expression would become clear once injury severity was accounted for. For this analysis, we modeled the expression of individual genes in injured mice as a function of treatment and a transcriptional injury-response score derived from denervation-associated markers. Genes used to construct the injury-response score were excluded from this analysis. The resulting severity-adjusted treatment effects were evaluated according to their direction relative to the expression levels in Uninjured muscle (Fig. 6A). TSA’s effects were selective (Fig. 6A). The 15 lipid/adipocyte genes were all reduced by injury, and TSA raised every one of them back toward uninjured levels. In contrast, TSA lowered nearly all injury-induced genes in the ECM/osteogenic (99% of 88 genes) and cell proliferation (99% of 137 genes) clusters toward Uninjured levels. This restorative pattern was weaker in the injury-induced immune/inflammatory cluster (65%). It was absent in the injury-induced muscle regeneration/denervation cluster (44%) and in the second cluster of genes lost with injury (33%). Thus, the severity-adjusted analysis suggested a selective treatment-associated change in specific transcriptional programs rather than a uniform attenuation of the molecular response to ACL injury. Next, we identified 66 candidate

**Figure 6.**
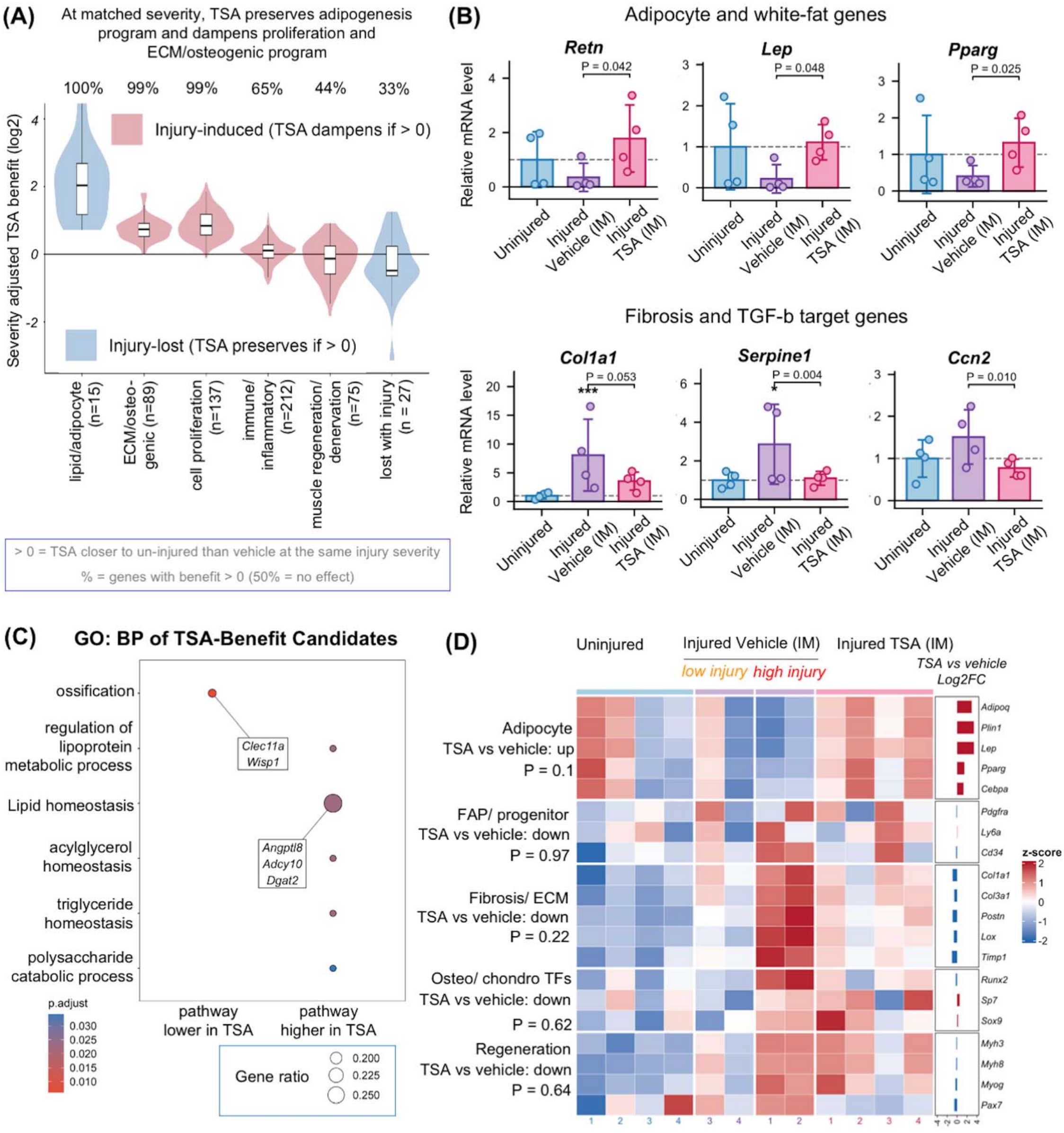
Severity-adjusted analysis indicates redirection of injury-associated quadriceps remodeling by TSA. **(A)** Severity-adjusted TSA effect for each transcriptional cluster defined in Figure 5. Among injured animals, expression of each gene was modeled as a function of treatment and transcriptional injury severity using limma-voom. Injury severity was represented by a denervation-marker score, and genes used to define that score were excluded from the corresponding treatment analysis. Positive values indicate expression closer to the Uninjured state in TSA-treated than vehicle-treated muscle at matched injury severity. Percentages indicate the fraction of genes within each cluster with a positive severity-adjusted TSA effect; 50% represents no directional enrichment. Violin plots show gene-wise treatment effects and overlaid boxplots summarize each distribution. **(B)** Selected adipocyte-associated and fibrosis/TGF-β-associated transcripts from quadriceps RNA sequencing, shown as DESeq2-normalized expression relative to the Uninjured mean. Bars show mean ± SD and points represent individual animals (n = 4/group). Asterisks indicate DESeq2 FDR relative to Uninjured (*FDR < 0.05; ***FDR < 0.001). Brackets indicate unadjusted Injured TSA versus Injured Vehicle P values where P < 0.1; no displayed gene reached FDR < 0.05 for this direct comparison. **(C)** Gene Ontology biological-process enrichment among 66 candidate TSA-responsive genes. Candidate genes showed concordant movement toward the Uninjured state in at least three of four TSA-treated animals and a severity-adjusted treatment effect with unadjusted P < 0.05. Selected genes contributing to enriched ossification and lipid-homeostasis terms are labeled. **(D)** Expression of representative adipocyte, FAP/progenitor, fibrosis/ECM, osteogenic/chondrogenic transcription-factor, and regeneration-associated genes across individual animals. Values are row z-scores; the right-hand column shows TSA-versus-vehicle log2 fold change. P values shown for gene sets were obtained using the limma fry test. ECM, extracellular matrix; FAP, fibro-adipogenic progenitor; FDR, false discovery rate.

TSA-responsive genes. To qualify, a gene needed a severity-adjusted treatment effect that was consistent across TSA-treated mice. Consistent with the cluster-level results, TSA shifted these genes toward Uninjured expression in both directions. Of these, 51 genes rose with injury and were lower with TSA treatment, and they were enriched for ossification (FDR = 0.006), including *Ccn4* (*Wisp1*) and *Clec11a* (osteolectin). The remaining 15 gene expression decreased with injury and were higher with TSA treatment, and they were enriched for lipid homeostasis (FDR = 0.023), including triglyceride and acylglycerol homeostasis and lipoprotein metabolism, with genes such as *Dgat2*, *Angptl8* and *Adcy10* (Fig. 6C). At the gene level, therefore, TSA suppressed osteogenic signals and restored lipid-handling genes.

Examination of individual genes further illustrated these transcriptional patterns (Fig. 6B). Among adipocyte-associated genes, *Retn*, *Lep*, and *Pparg* showed higher expression in Injured TSA muscle than in Injured Vehicle muscle (unadjusted P = 0.042, 0.048, and 0.025, respectively). *Adipoq* showed a similar directional change (unadjusted P = 0.052; Fig. S6A). Conversely, genes associated with fibrosis and TGF-β signaling, including *Col1a1*, *Serpine1*, and *Ccn2*, showed lower expression in TSA-treated muscle (unadjusted P = 0.053, 0.004, and 0.010, respectively; Fig. 6B). *Acta2* expression also showed a downward trend with TSA treatment (unadjusted P = 0.071; Fig. S6B). Although none of these selected genes reached an FDR of less than 0.05 in the direct comparison between Injured TSA and Injured Vehicle muscle, their directional changes were consistent with the severity-adjusted transcriptional profiles.

Analysis of representative gene sets showed that TSA-treated muscle had higher expression of adipocyte genes and lower expression of fibrosis/ECM genes. By contrast, FAP identity markers, osteogenic and chondrogenic transcription factors, and muscle regeneration markers did not change consistently with treatment (Fig. 6D). These trends did not reach statistical significance in the unadjusted comparison between injured groups. The higher adipocyte gene expression was not accompanied by consistent increases in brown or beige fat genes (*Ucp1*, *Cidea*, *Elovl3* and *Prdm16*), which suggests white rather than thermogenic adipocyte programs (Fig. S6C). Finally, in an exploratory analysis across injured mice, *Ccn4* (*Wisp1*) expression tended to vary inversely with the adipocyte program score, although variability between animals was high (Spearman ρ = −0.60, P = 0.12; Fig. S6D).

Collectively, these analyses indicated that TSA treatment was associated with a coordinated directional shift in fibro-osteogenic and lipid/adipocyte-associated transcriptional programs. These observations were consistent with the descriptively lower fibrosis scores and the presence of adipocyte-like structures in TSA-treated quadriceps observed histologically (Fig. 4).

### Deconvolution identifies the stromal compartment as the main target in injury-associated quadriceps remodeling

To investigate the potential cellular origins of the transcriptional programs identified following ACL injury, we performed computational deconvolution of the bulk quadriceps RNA-seq data using a reference single-cell transcriptomic atlas of uninjured and regenerating mouse skeletal muscle (Fig. 7A). Mature skeletal muscle accounted for the largest estimated fraction of total RNA across all samples, with no significant difference among experimental groups (P = 0.72; Fig. 7B). The remaining RNA was attributed primarily to smooth muscle/pericytes, endothelial cells, fibro-adipogenic progenitors (FAPs), tenocytes, neural/glial/Schwann cells, and macrophage/monocyte populations.

**Figure 7.**
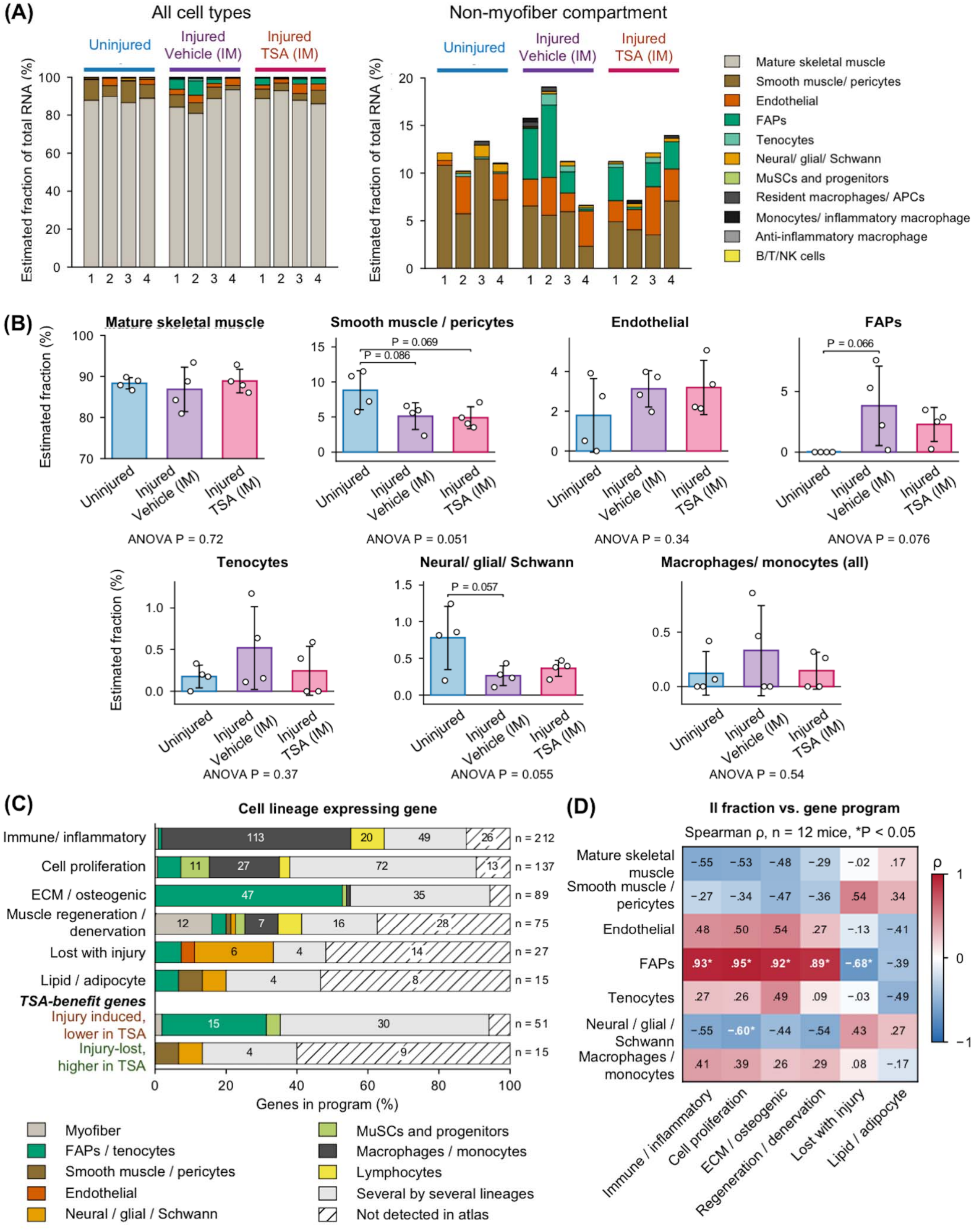
Transcriptomic deconvolution implicates stromal/FAP-associated remodeling after ACL rupture. **(A)** Estimated cell-type composition of each quadriceps RNA-seq sample. Left, estimated fraction of total RNA assigned to all 11 reference cell types. Right, the same data with mature skeletal muscle omitted to visualize less abundant populations. Each bar represents one animal. **(B)** Estimated cell-type fractions by experimental group for detected populations and for combined macrophage/monocyte populations. Bars show mean ± SD and points represent individual animals. One-way ANOVA P values are shown beneath each panel; Tukey HSD comparisons with P < 0.1 are indicated by brackets. Muscle stem/progenitor cells and B/T/NK-cell populations were not detected in these samples. **(C)** Reference-atlas lineage assignment for genes comprising the injury-responsive clusters and TSA-associated candidate sets. A gene was assigned to a lineage when that lineage accounted for at least 50% of its expression in the reference atlas. Numbers within bars indicate gene counts; n indicates the number of genes in each set. **(D)** Exploratory Spearman correlations across all 12 animals between estimated cell-type fraction and expression-cluster score. Asterisks indicate uncorrected P < 0.05. Deconvolution used ν-support-vector regression (CIBERSORT) with a 964-gene signature matrix generated from a single-cell atlas of uninjured and regenerating mouse skeletal muscle (De Micheli et al., 2020; GSE143437). FAP, fibro-adipogenic progenitor; MuSC, muscle stem cell; APC, antigen-presenting cell; ECM, extracellular matrix.

Among the non-myofiber populations, the estimated contribution of FAP-associated RNA showed a particularly notable change following ACL injury. While the deconvolution algorithm did not resolve a detectable FAP-associated RNA fraction in Uninjured muscle, FAP-associated RNA accounted for approximately 3.8% and 2.3% of total RNA in Injured Vehicle and Injured TSA muscle, respectively (Fig. 7A,B). The overall difference among groups did not reach statistical significance (one-way ANOVA, P = 0.076), although the Injured Vehicle group showed a trend toward a higher estimated FAP-associated fraction relative to the Uninjured group (Tukey’s HSD, P = 0.066). No significant difference in the estimated FAP-associated RNA fraction was observed between the two injured groups. Consistent with this observation, the expression of representative FAP/progenitor identity markers, including *Pdgfra*, *Ly6a*, and *Cd34*, did not differ significantly between Injured Vehicle and Injured TSA muscle (P = 0.97; Fig. 6D).

We next examined the association of individual genes within the injury-responsive transcriptional clusters with specific cellular lineages in the reference atlas (Fig. 7C). Of the 89 genes in the ECM/osteogenic cluster, 47 were assigned predominantly to the stromal compartment comprising FAPs and tenocytes, while 35 were shared among multiple cellular lineages. As expected, a substantial proportion of the genes in the immune/inflammatory cluster were associated with macrophage/monocyte and lymphocyte lineages. Among the 51 injury-induced candidate genes with lower expression following TSA treatment, 15 were assigned predominantly to the stromal compartment and 30 were shared among multiple lineages. None of these 51 genes was assigned specifically to the macrophage/monocyte lineage. In comparison, several genes in the lipid/adipocyte cluster were either shared among multiple lineages or could not be assigned using the reference atlas.

We further examined the relationships between the estimated RNA contributions of individual cellular populations and the expression scores of the six transcriptional clusters across all 12 quadriceps samples (Fig. 7D). The estimated FAP-associated RNA fraction showed strong positive correlations with the expression scores of the ECM/osteogenic (Spearman ρ = 0.92), cell proliferation (ρ = 0.95), immune/inflammatory (ρ = 0.93), and muscle regeneration/denervation (ρ = 0.89) clusters. In contrast, its correlation with the lipid/adipocyte cluster was weaker and negative (ρ = − 0.39). These correlations were exploratory and were not corrected for multiple comparisons.

Taken together, the reference-atlas lineage assignments and deconvolution results suggested a substantial stromal contribution to the ECM/osteogenic transcriptional response following ACL injury. Notably, the directional changes in fibro-osteogenic and adipocyte-associated genes following TSA treatment were not accompanied by a statistically detectable change in the estimated FAP-associated RNA fraction or the expression of FAP identity markers. However, these bulk transcriptomic analyses could not distinguish changes in the abundance of stromal populations from changes in their transcriptional states.

### Quadriceps transcriptional remodeling is differentially associated with early and late limb offloading

To further examine the relationship between functional recovery and the transcriptional response of quadriceps muscle, we compared longitudinal weight-bearing measurements with gene-program expression scores in the same animals used for RNA sequencing (Fig. 8A). Considerable inter-animal variability was observed in both the magnitude of injured-limb offloading and the subsequent recovery of weight-bearing symmetry.

**Figure 8.**
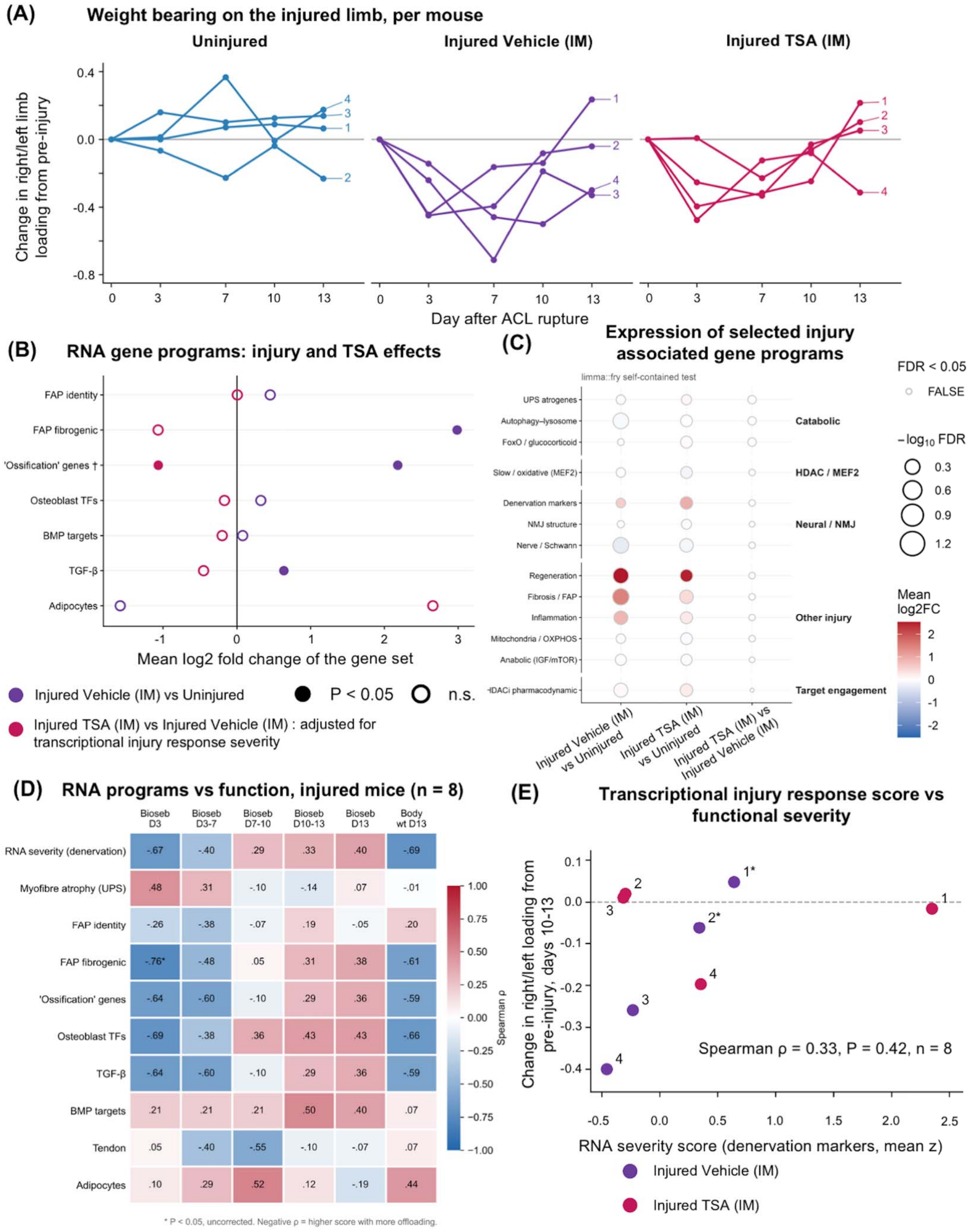
Relationship between longitudinal limb offloading and quadriceps transcriptional remodeling following ACL rupture. **(A)** Static weight bearing for each animal included in RNA sequencing (n = 4/group). Offloading is expressed as the percentage-point decrease in the proportion of total hindlimb load supported by the injured right limb relative to that animal’s pre-injury baseline; 0 indicates baseline loading and positive values indicate unloading. **(B)** Mean log2 fold change of selected transcriptional programs for injury (Injured Vehicle versus Uninjured) and for TSA treatment at matched transcriptional injury severity. Filled points indicate P < 0.05 by fry gene-set testing. The ossification-associated set marked by † was derived from TSA-responsive genes and therefore does not represent an independent test. **(C)** Self-contained fry tests of catabolic, HDAC/MEF2, neural/NMJ, other injury-associated, and HDAC-inhibitor target-engagement modules. Color indicates mean log2 fold change and symbol size indicates −log10 FDR; no module reached FDR < 0.05. **(D)** Exploratory Spearman correlations between per-animal transcriptional-program scores and limb offloading over the indicated time intervals, or body weight at day 13, among injured animals (Injured Vehicle and Injured TSA pooled; n = 8). Asterisks indicate uncorrected P < 0.05. **(E)** Relationship between denervation-marker RNA severity score and offloading during days 10–13 among injured animals. FAP: fibro-adipogenic progenitor; NMJ: neuromuscular junction; FDR: false discovery rate.

Analysis of selected gene sets showed increased expression of FAP fibrogenic and ossification-associated programs and reduced expression of adipocyte-associated genes in Injured Vehicle muscle relative to Uninjured muscle (Fig. 8B). The severity-adjusted comparison between Injured TSA and Injured Vehicle muscle showed directional changes in these programs, consistent with the results in Fig. 6. Additional gene-set analyses examined conventional muscle atrophy-associated pathways, including ubiquitin-proteasome, autophagy-lysosome, and FoxO/glucocorticoid signaling, as well as HDAC/MEF2 signaling, denervation, neuromuscular junction organization, regeneration, and anabolic signaling. Although several of these programs showed directional changes following injury, none reached statistical significance after correction for multiple testing (FDR < 0.05; Fig. 8C).

Among the injured mice (n = 8), the FAP fibrogenic expression score measured at day 14 was correlated with the degree of limb offloading on day 3, such that mice that unloaded the injured limb more had higher fibrogenic scores (Spearman ρ = -0.76, uncorrected P < 0.05; Fig. 8D). Ossification-associated genes, osteoblast transcription factors and TGF-β-associated genes showed correlations in the same direction (ρ = -0.64, -0.69 and -0.64, respectively), although these did not reach nominal statistical significance. The associations between these transcriptional programs and limb loading were weaker and in the opposite direction during the later stages of functional recovery. For example, the correlation between the FAP fibrogenic score and loading over days 10-13 was ρ = 0.31.

Furthermore, the denervation-marker-derived transcriptional injury-response score did not correlate significantly with limb offloading during days 10-13 (ρ = 0.33, P = 0.42; Fig. 8E). Some animals exhibiting near-baseline weight bearing toward the end of the experimental period continued to exhibit pronounced injury-associated transcriptional changes in their quadriceps. Although limited by sample size and not corrected for multiple comparisons, these exploratory analyses showed that quadriceps transcriptional programs tracked early limb offloading (days 0-3) but not weight-bearing at day 13, suggesting that recovery of limb loading can occur before the muscle transcriptional response to injury resolves.

## DISCUSSIONS

Quadriceps weakness and abnormal limb loading following ACL injury can persist despite surgical reconstruction and rehabilitation and are thought to contribute to the development of PTOA^2,6,22^. In this study, we investigated the early structural and transcriptional response of quadriceps muscle to non-invasive ACL rupture and whether this response could be modified by intramuscular administration of the HDAC inhibitor TSA. TSA-treated mice showed less unloading of the injured limb at selected time points, increased spontaneous activity toward the end of the two-week experimental period, and lower histopathological scores for quadriceps fibrosis and tibial enthesophyte formation. Interestingly, the transcriptional response of quadriceps muscle to ACL injury was characterized not only by the activation of inflammatory and muscle regeneration-associated programs but also by a prominent ECM and ossification-associated program and a reduction in lipid-associated gene expression. Severity-adjusted transcriptional analysis suggested that TSA preferentially attenuated the fibro-osteogenic and proliferative programs while increasing the expression of lipid/adipocyte-associated genes. Together with the adipocytes seen in TSA-treated muscle and the assignment of many injury-responsive genes to muscle-resident stromal cells, these changes suggest that HDAC inhibition redirects the muscle remodeling response rather than broadly suppressing the response to joint injury.

The consequences of ACL injury on quadriceps muscle have traditionally been investigates in the context of AMI, muscle atrophy, and loss of contractile function. In our study, despite considerable unloading of the injured limb and reduced spontaneous activity following injury, we did not observe a statistically significant reduction in the relative cross-sectional area of the quadriceps at day 14. Furthermore, while several transcriptional programs associated with muscle regeneration and denervation were induced following injury, targeted gene-set analyses did not identify statistically significant changes in conventional muscle catabolic programs after correction for multiple comparisons. These observations do not exclude the development of muscle atrophy, particularly given the limited number of animals used for CSA measurements and the relatively short experimental period. However, the extent of transcriptional remodeling observed in the quadriceps suggests that the early muscle response to ACL injury extends beyond changes in muscle size. Increased myostatin expression, expansion of fibrogenic cell populations, and deterioration of muscle quality have previously been reported in patients following ACL injury^9^. More recently, Thomas et al. identified changes in the epigenetic and transcriptional profiles of quadriceps myonuclei following ACL injury in mice, including increased expression of fibrosis-associated genes and reduced expression of metabolic genes^10^. Our observations are consistent with these findings and further suggest that the early muscle response involves multiple cellular compartments and biological processes that may not be adequately captured by gross morphological or functional measurements alone.

One of the interesting findings of this study was the enrichment of biological processes associated with skeletal development and ossification within the injury-induced ECM gene cluster in quadriceps muscle. Although increased ECM deposition and fibrosis are commonly associated with pathological remodeling of skeletal muscle, muscle-resident mesenchymal progenitors can also undergo osteogenic differentiation under certain conditions. Fibro-adipogenic progenitors (FAPs), which reside in the muscle interstitium and support muscle regeneration following injury, can contribute to both fibrosis and intramuscular fat accumulation when the local tissue environment is altered for extended periods of time^23,24^. Previous studies have also demonstrated the osteogenic potential of muscle-resident mesenchymal progenitors in response to BMP signaling and their contribution to heterotopic ossification^25,26^. Among the injury-responsive genes identified in our study were *Ccn4* (*Wisp1*) and *Clec11a*, both of which have previously been implicated in osteogenesis. WISP1 enhances BMP-2-mediated osteogenic differentiation, whereas osteolectin, encoded by *Clec11a*, promotes osteogenic differentiation and contributes to the maintenance of the adult skeleton^27,28^. Although we did not observe or directly assess ectopic bone formation within the quadriceps, the concurrent activation of ECM, connective tissue development, and ossification-associated genes suggests a broader fibro-osteogenic remodeling response following ACL injury. Some of these genes participate in multiple biological processes, including those associated with tissue repair, and their expression does not necessarily indicate commitment toward an osteogenic lineage. Nevertheless, the emergence of such a transcriptional program within a muscle that is not the primary site of traumatic injury raises interesting questions regarding the regulation of muscle-resident stromal cells following joint injury.

Our rationale for using TSA was based, in part, on previous observations that HDAC inhibition can attenuate pathological changes in skeletal muscle following alterations in its mechanical environment. HDAC-mediated transcriptional regulation has been implicated in muscle atrophy following denervation, and pharmacological inhibition of HDACs has been shown to attenuate muscle atrophy following mechanical unloading^14,15^. In our recent study using a mouse model of hindlimb unloading, TSA treatment attenuated unloading-induced changes in chromatin organization, gene expression, muscle morphology, and locomotor activity^16^. However, unlike sustained hindlimb unloading, ACL injury simultaneously alters neuromuscular activation, limb loading, and the biochemical environment surrounding the muscle. The resulting biological response may therefore differ from that associated with conventional disuse. Indeed, the severity-adjusted analysis in the present study suggested that the transcriptional response to TSA was not uniform across the injury-induced gene clusters. While nearly all genes within the ECM/osteogenic, cell proliferation, and lipid/adipocyte-associated clusters exhibited directional changes opposing those associated with injury, considerably fewer genes within the regeneration/denervation cluster exhibited such changes. The immune/inflammatory cluster showed an intermediate response. Our observations raise the possibility that HDAC inhibition also influences the stromal-associated remodeling response following ACL injury. However, given the broad-spectrum activity of TSA against multiple HDAC isoforms and the involvement of HDACs in the regulation of both histone and non-histone proteins, the effects observed in this study cannot be attributed specifically to changes in chromatin organization or to the inhibition of a particular HDAC isoform.

The opposing changes in fibro-osteogenic and lipid/adipocyte-associated gene expression following TSA treatment may reflect alterations in the functional state of muscle-resident stromal populations. Reference-atlas-based lineage assignment indicated that a substantial proportion of genes within the injury-induced ECM/osteogenic cluster were predominantly expressed by FAPs and tenocytes. Furthermore, the estimated contribution of FAP-associated RNA to the bulk quadriceps transcriptome was positively correlated with the expression of several injury-induced transcriptional programs. Interestingly, the directional changes in fibro-osteogenic and adipocyte-associated genes following TSA treatment were not accompanied by statistically detectable changes in either the estimated FAP-associated RNA fraction or the expression of representative FAP identity markers. Previous studies have demonstrated that HDAC inhibitors can modify the functional phenotype of FAPs in dystrophic muscle through changes in chromatin remodeling and microRNA-mediated regulation^17,18^. The differentiation of muscle-resident mesenchymal progenitors is also dependent on their local signaling environment. For example, TGF-β signaling promotes the expression of fibrosis-associated genes in PDGFRα-positive mesenchymal progenitors^29^. In our study, the lower expression of TGF-β-associated genes, including *Serpine1* and *Ccn2*, together with changes in collagen and ossification-associated genes and increased expression of adipocyte-associated genes, raises the possibility that TSA alters the balance between fibrogenic and adipogenic remodeling in injured muscle. However, neither changes in TGF-β signaling activity nor the differentiation of individual stromal cells were directly assessed. Furthermore, the absence of statistically significant differences in estimated FAP-associated RNA fractions does not establish that FAP abundance remained unchanged. Whether the observed transcriptional changes result from altered stromal cell abundance, changes in the transcriptional state of individual cells, or a combination of both remains to be determined.

The appearance of adipocyte-like structures in TSA-treated quadriceps was somewhat unexpected given previous studies investigating the effects of HDAC inhibition on skeletal muscle. Intramuscular fat accumulation is generally associated with reduced muscle quality and impaired function, and fatty infiltration of rotator cuff muscle is an important predictor of poor functional outcomes following tendon repair^30,31^. Interestingly, Liu et al. demonstrated that systemic administration of TSA reduced fatty infiltration following rotator cuff injury in mice^19^. The authors also reported that TSA inhibited conventional adipogenic differentiation of FAPs while promoting their differentiation toward a brown/beige adipocyte phenotype. In contrast, the increased expression of adipocyte-associated genes observed in our study, including *Pparg*, *Adipoq*, *Retn*, and *Lep*, was not accompanied by a consistent increase in the expression of brown/beige adipocyte-associated genes. Differences in the nature of injury, anatomical location, local inflammatory and mechanical environments, and the route, dose, and duration of TSA administration may contribute to these apparently different responses. It is also possible that the adipocyte-associated changes observed in our study arise indirectly from alterations in the post-injury signaling environment rather than from a direct pro-adipogenic effect of TSA. While excessive deposition of fibrotic ECM can impair muscle compliance and force transmission^32^, replacement of functional muscle tissue with adipose tissue can also be detrimental. Thus, although the appearance of adipocyte-like structures coincided with lower fibrosis scores and improved functional outcomes in TSA-treated mice, we cannot conclude that increased adipogenesis contributed to the functional improvements. Whether these structures represent a transient response during early tissue remodeling or contribute to persistent fatty infiltration will require investigation over a longer period.

From a functional perspective, the lower magnitude of injured-limb unloading at selected time points and the greater spontaneous activity toward the end of the experimental period are important observations. Restoration of quadriceps function and appropriate limb loading are central goals of rehabilitation following ACL injury and reconstruction^33,34^. Physiological mechanical loading is necessary for the maintenance of articular cartilage, whereas both prolonged unloading and abnormal mechanical loading can contribute to its degeneration^35^. Interestingly, the functional differences between TSA- and vehicle-treated mice in the present study occurred without statistically detectable differences in gross quadriceps CSA. It is therefore possible that aspects of muscle remodeling other than muscle size, including changes in ECM composition, tissue mechanical properties, and neuromuscular function, contribute to the observed differences in limb use. However, neither quadriceps contractile function nor tissue mechanical properties were directly measured in this study. Furthermore, static weight bearing and spontaneous activity are influenced by joint stability, inflammation, pain, and behavioral factors in addition to muscle function. Consequently, the observed functional improvements cannot be attributed exclusively to changes within the quadriceps.

Another interesting observation was the relationship between the history of limb offloading and the transcriptional response of quadriceps muscle at day 14. Among the injured mice, the expression of FAP-associated fibrogenic genes at the terminal endpoint was positively correlated with the extent of limb offloading during the early post-injury period. Similar directional associations were observed for several other stromal-associated transcriptional programs, although these did not reach nominal statistical significance. In comparison, associations between these transcriptional programs and limb offloading toward the end of the experimental period were generally weaker. Some mice that exhibited near-baseline limb loading at the end of the experimental period continued to show pronounced injury-associated transcriptional changes in their quadriceps. These observations raise the possibility that the biological state of the muscle following joint injury is influenced not only by its current mechanical environment but also by its previous mechanical and biochemical exposures. Mechanical forces transmitted to the nucleus can alter chromatin organization and transcriptional regulation, potentially influencing the subsequent response of cells to mechanical stimuli^12,13^. However, recovery of gross limb loading does not necessarily indicate restoration of physiological muscle recruitment, local tissue deformation, or the mechanical environment experienced by individual muscle-resident cells. Furthermore, ongoing inflammatory or neuromuscular disturbances may contribute to the transcriptional abnormalities observed at day 14. Given the exploratory nature of the correlation analyses and the availability of transcriptomic data at only one time point, the present findings do not establish a persistent mechanical memory within the quadriceps. Nevertheless, they suggest that recovery of whole-limb function and normalization of the muscle phenotype may occur on different timescales, a possibility that warrants further investigation in the context of rehabilitation following joint injury.

Although the primary focus of this study was the remodeling response of quadriceps muscle, the lower tibial enthesophyte scores observed in TSA-treated mice raise the question of whether alterations in the muscle phenotype could also influence early pathological changes within the joint. Osteophytes and enthesophytes develop through processes involving chondrogenic and osteogenic differentiation of progenitor cells and are influenced by local mechanical and biochemical signals^36^. In this context, it is interesting that two of the injury-induced genes with lower expression following TSA treatment, *Ccn4* and *Clec11a*, encode secreted proteins with osteogenic activity. In addition to its involvement in osteogenesis, WISP1 has been implicated in cartilage degeneration in experimental osteoarthritis^37^. Thus, changes in the expression and potentially the secretion of such factors from muscle-resident cells could influence the biological environment of neighboring joint tissues. Recent work by Keeble et al.^11^, demonstrating that pharmacological clearance of senescent cells attenuated both muscle atrophy and cartilage pathology following ACL injury, further highlights the importance of considering pathological processes across both muscle and joint compartments. However, the expression of a gene within the quadriceps does not establish that its encoded protein is secreted from the muscle, reaches the joint, or contributes to joint pathology. Moreover, HDAC inhibitors have previously been investigated for their direct effects on cartilage and inflammatory processes within the joint^38^. The lower enthesophyte scores following TSA administration may therefore reflect direct effects of TSA on joint-resident cells, indirect effects mediated through changes in muscle biology or limb loading, or a combination of these mechanisms. Investigation of these possibilities will be important in establishing whether the biological response of the quadriceps contributes to the development of PTOA.

Subcutaneous administration of TSA at the same dose produced similar histological trends but less apparent improvements in spontaneous activity than IM administration. However, the smaller SQ groups and lack of pharmacokinetic measurements preclude conclusions regarding route-dependent efficacy or muscle-specific drug action. Repeated TSA administration was not associated with consistent reductions in body weight or adverse changes in serum biochemical parameters. Nevertheless, variability in AST and creatine kinase, together with the limited sample size and treatment duration, warrants further investigation. Future studies examining dose, administration route, and tissue-specific drug exposure will be necessary to optimize the effects of TSA on muscle remodeling while minimizing potential systemic toxicity.

There are several limitations of this study. The relatively small number of animals, particularly for histopathological and transcriptomic analyses, limited our ability to detect treatment-associated differences in the presence of considerable inter-animal variability. Indeed, only one gene met the differential-expression criteria in the direct comparison between TSA- and vehicle-treated muscle. To investigate coordinated transcriptional changes in the presence of this variability, we performed an additional analysis accounting for the transcriptional injury-response score. Although this analysis revealed interesting differences in the directional response of the gene clusters to TSA, the score was derived from gene expression measured following treatment and therefore may itself have been influenced by TSA. Furthermore, the selection of candidate TSA-responsive genes was based on nominal P values and their expression patterns within the same dataset. These analyses should therefore be considered exploratory rather than independent confirmation of treatment effects. Bulk RNA sequencing and reference-atlas-based deconvolution cannot distinguish changes in cellular abundance from changes in the transcriptional state of individual cells. The absence of mature adipocytes in the reference atlas further limits our interpretation of changes in adipocyte-associated gene expression. Cell-specific transcriptional analysis, together with immunohistochemical characterization and lineage tracing of muscle-resident stromal populations, will be necessary to establish their contributions to the observed remodeling response. We also did not measure HDAC activity or histone acetylation in the quadriceps and therefore cannot establish local target engagement or a specific epigenetic mechanism.

Additional limitations include the exclusive use of female mice, the absence of a sham-anesthetized and sham-injected control group, and the lack of blinding during behavioral assessments. Sex-dependent differences in the progression of PTOA following non-invasive ACL injury have previously been reported using this mouse model^21^, and it will be important to determine whether the muscle remodeling response and its susceptibility to HDAC inhibition also differ between sexes. Finally, our study focused on the early post-injury period, with histological and molecular outcomes assessed at a single terminal time point. While this allowed us to investigate the biological response of the quadriceps before the development of more advanced joint pathology, it remains unknown whether the observed changes persist over time or influence the subsequent progression of PTOA.

In summary, our findings suggest that ACL injury induces a complex biological response in quadriceps muscle that extends beyond conventional muscle atrophy and involves prominent stromal-associated fibro-osteogenic remodeling. The transcriptional and histological changes observed following intramuscular TSA administration suggest that this early remodeling response may be amenable to pharmacological modification. Of particular interest is the possibility of modifying the functional phenotype of muscle-resident stromal populations during the period following joint injury, when changes in the mechanical and biochemical environments of the muscle are initiating tissue remodeling. Future studies integrating cell-specific transcriptional and epigenetic analyses with measurements of muscle contractile function, tissue mechanics, and long-term joint pathology will help establish the functional consequences of such interventions. The recent clinical translation of HDAC inhibitors, including givinostat for the treatment of Duchenne muscular dystrophy^39^, further motivates investigation of this class of compounds in other musculoskeletal conditions.

More broadly, understanding and regulating the biological response of skeletal muscle to joint injury may provide opportunities to complement existing rehabilitation strategies, which primarily focus on restoring joint stability, muscle strength, and mobility, and potentially improve long-term musculoskeletal health.

## CONFLICT OF INTEREST

The authors declare no conflict of interest.

## ACKNOWLEDGEMENT

The authors acknowledge grant funding from NSF 2322878 and NSF 2236710. The authors utilized the ChatGPT for editing of the manuscript and Claude for assistance with data analysis.

## SUPPLEMENTARY FIGURES

**Figure S1.**
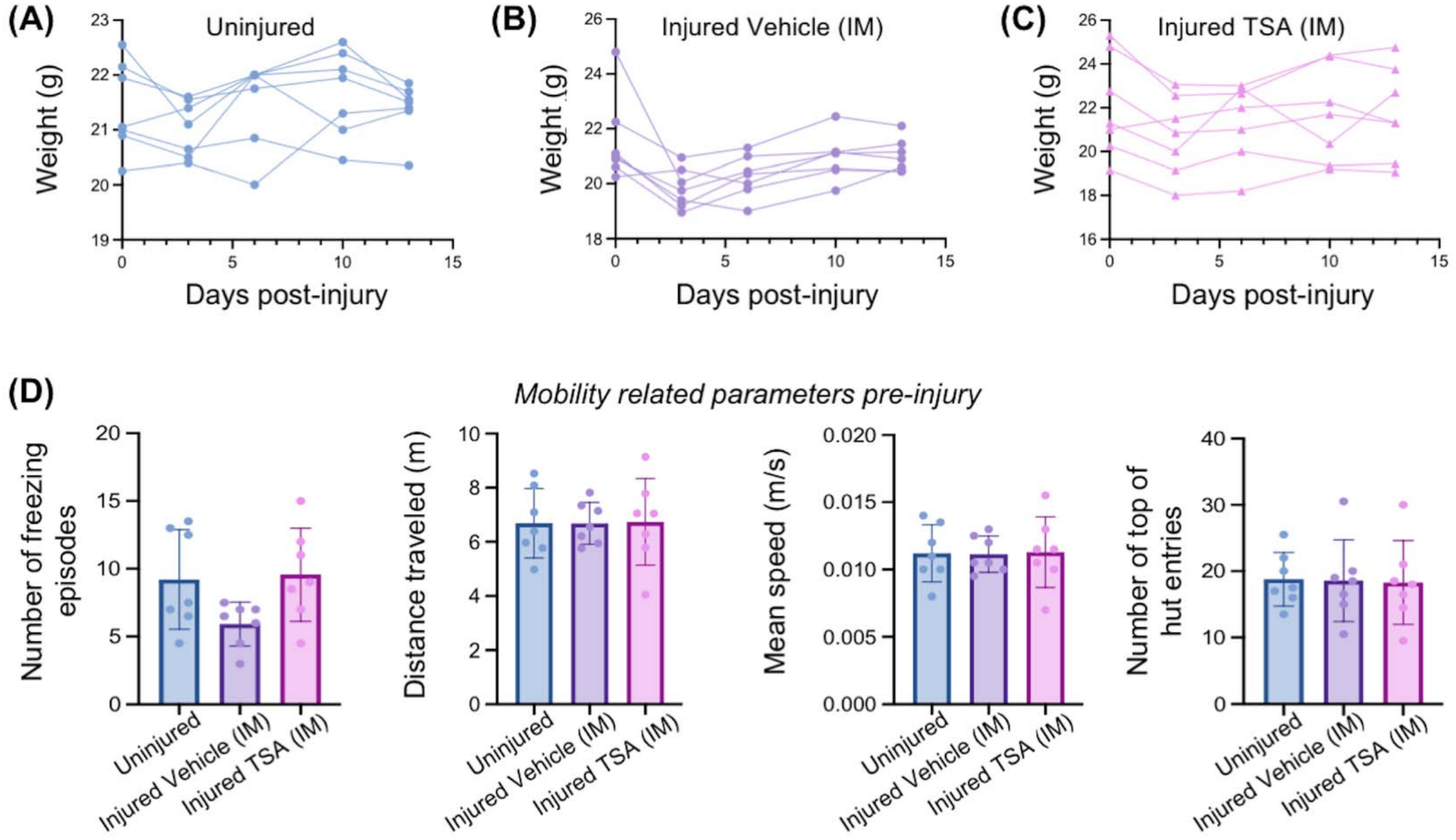
Body weight and pre-injury behavioral measurements. **(A–C)** Body weight trajectories for individual animals in the Uninjured, Injured Vehicle (IM), and Injured TSA (IM) groups during the experimental period. **(D)** Pre-injury open-field measurements of freezing episodes, distance traveled, mean speed, and entries onto the top of the shelter (n = 7/group). Bars show mean ± SD and points represent individual animals.

**Figure S2.**
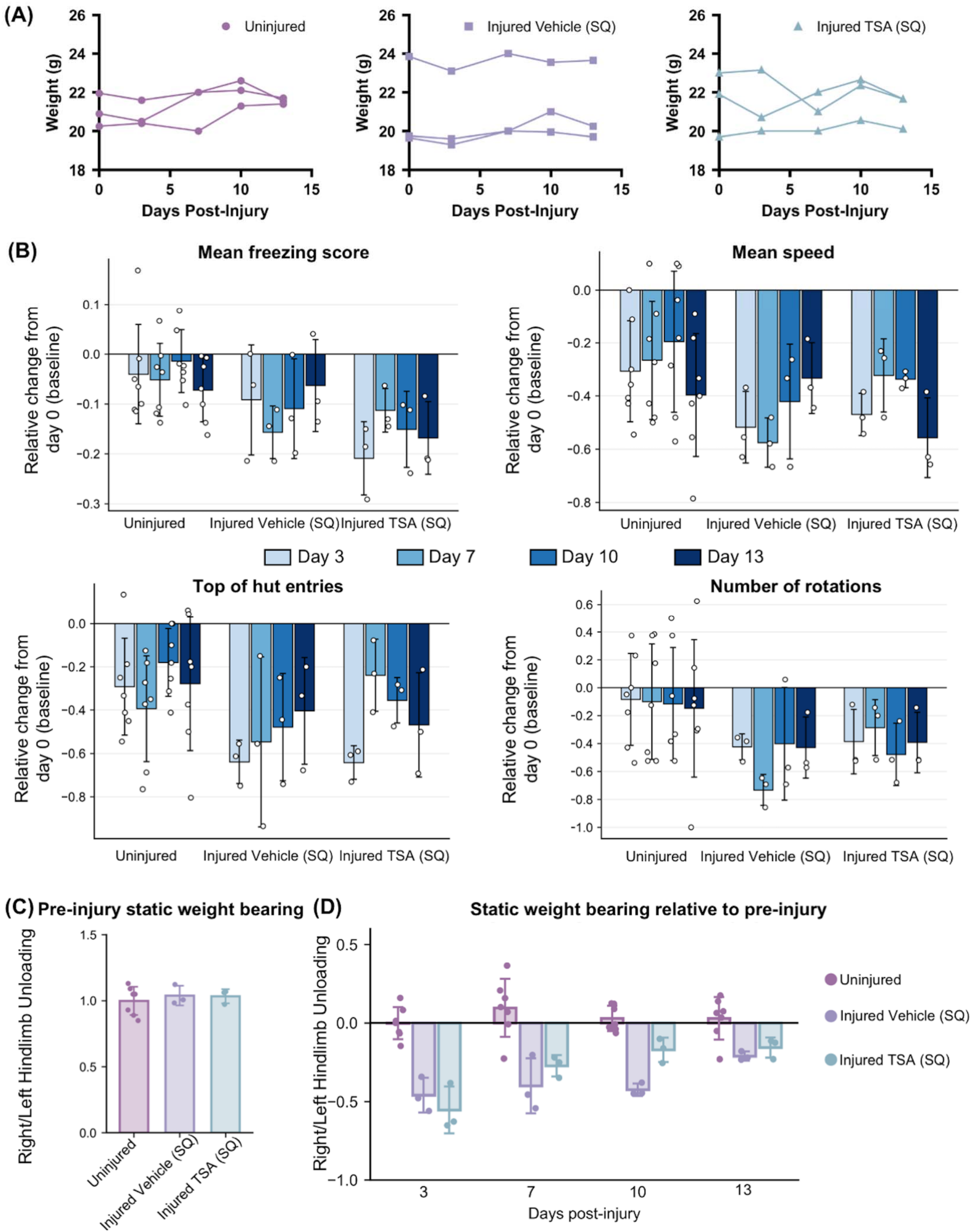
Longitudinal assessment of weight change, open-field mobility behavior and weight change following subcutaneous treatment. **(A)** Weight change of individual animals over the experimental time period. **(B)** Animals were evaluated in the ANY-maze open-field arena before injury and on days 3, 7, 10, and 13 after injury. Post-injury measurements (Freezing score, mean speed, entries onto the top of the shelter, rotations) are expressed relative to each animal’s pre-injury baseline as (post-injury value − baseline)/baseline. A value of 0 indicates no change from baseline. Groups were Uninjured (n = 7), Injured Vehicle (SQ) (n = 3), and Injured TSA (SQ) (n = 3). Bars show mean ± SD and points represent individual animals. No inferential statistical comparisons were performed. **(C)** Pre-injury static weight bearing, expressed as the ratio of right-to-left hindlimb loading; a value of 1 indicates symmetric loading. **(D)** Static weight bearing on days 3, 7, 10, and 13 after injury, expressed as the change from each animal’s pre-injury right-to-left loading ratio. Negative values indicate unloading of the injured limb.

**Figure S3.**
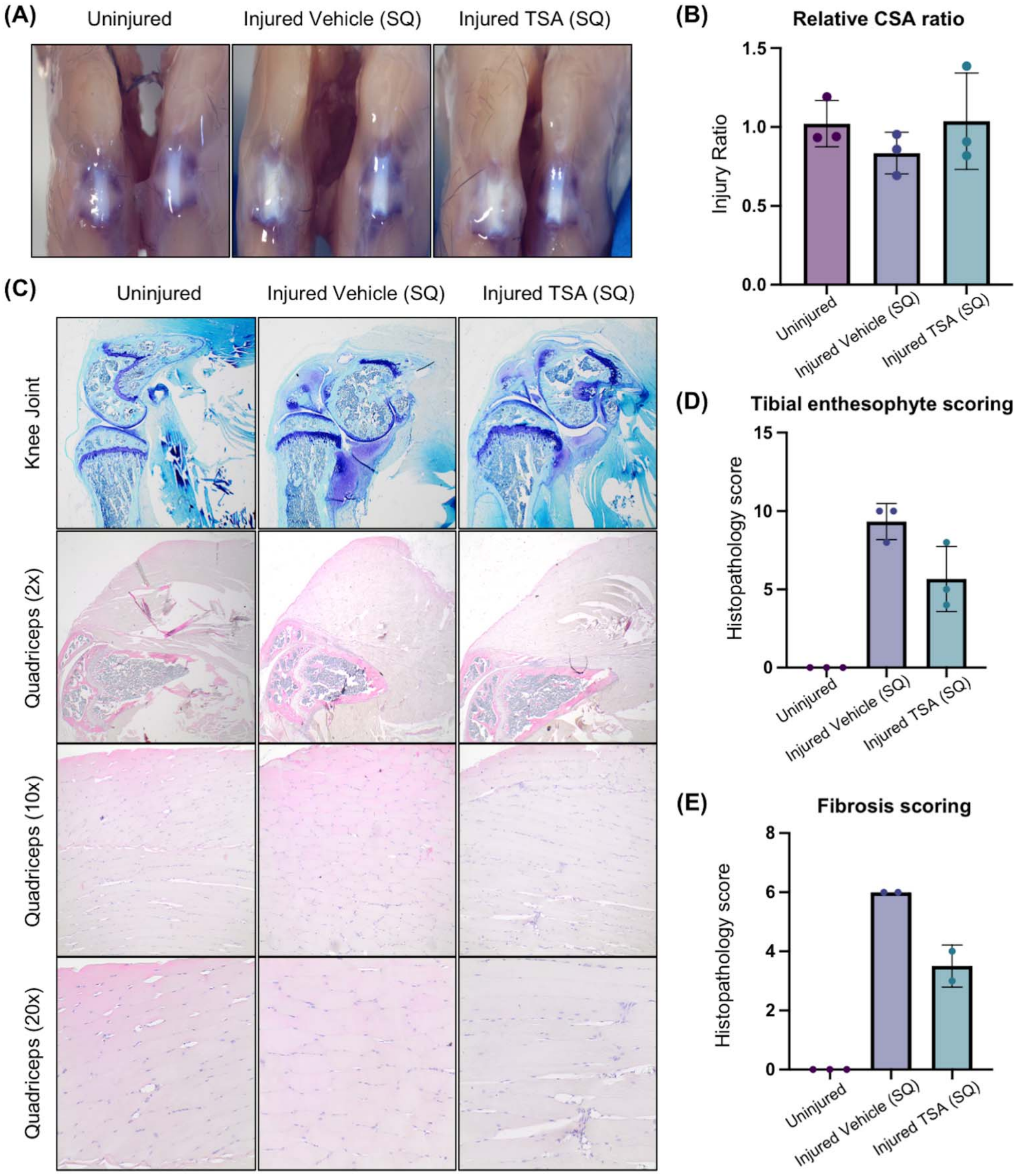
Histological and morphological outcomes following subcutaneous TSA administration. SQ, subcutaneous administration of vehicle or TSA (1.5 mg/kg on days 1, 3, 7, and 10 after injury). **(A)** Representative gross images of the right and left hindlimbs at day 14 from Uninjured, Injured Vehicle (SQ), and Injured TSA (SQ) animals. **(B)** Relative quadriceps cross-sectional area, expressed as the injured-to-contralateral limb ratio and normalized to body weight (n = 3/group). **(C)** Representative images of sagittal sections of knee joints collected at day 14. Tissue slices were stained with toluidine blue and fast green, and quadriceps sections were stained with H&E and are shown at 2×, 10×, and 20× objective magnifications. **(D)** Tibial enthesophyte score (n = 3/group). **(E)** Quadriceps fibrosis score (n = 3 Uninjured; n = 2/group for Injured Vehicle and Injured TSA). Bars show mean ± SD and points represent individual animals. Histopathology scores are descriptive without ay statistical analysis due to small samples size.

**Figure S4.**
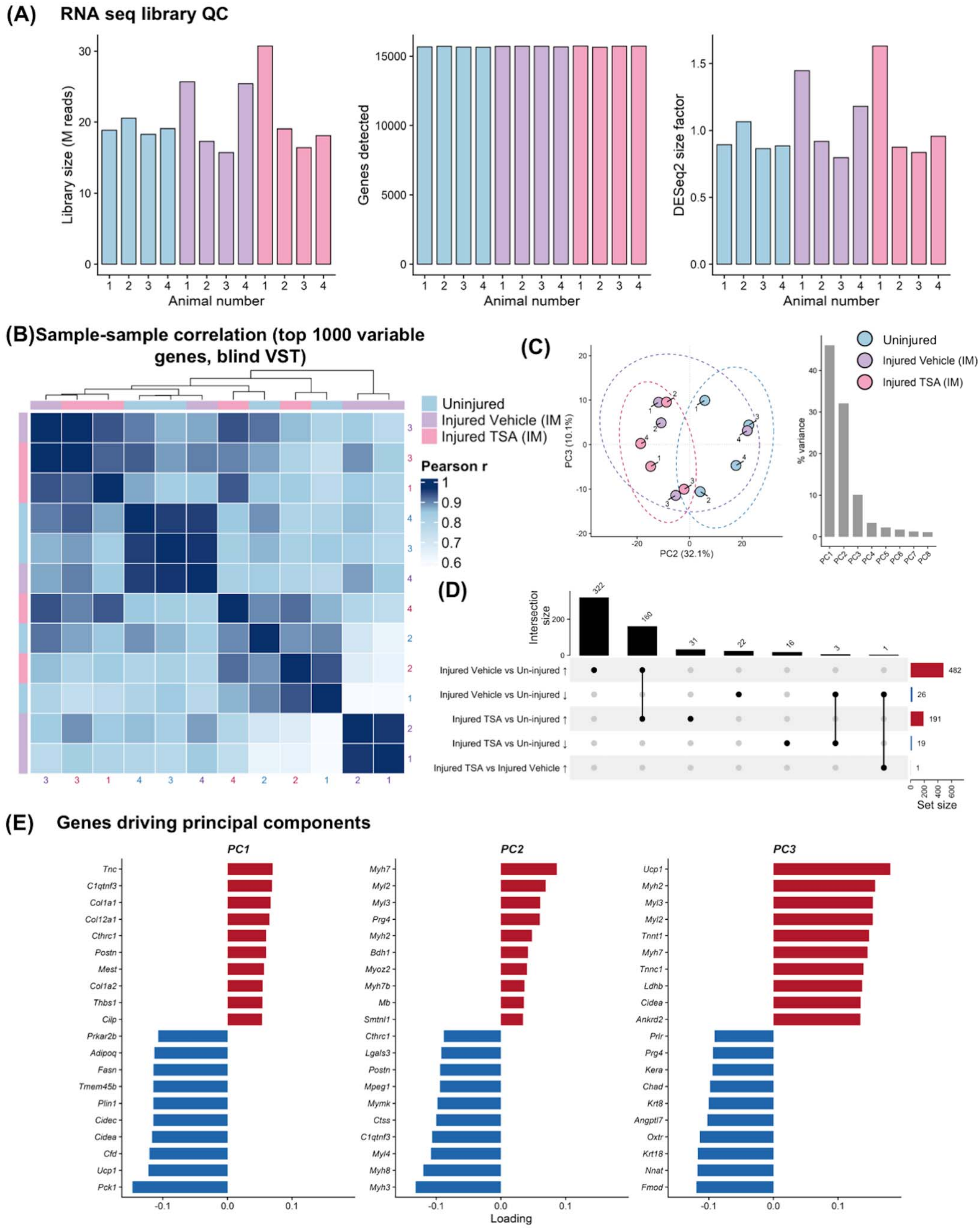
RNA-seq quality control and sample structure. **(A)** Library size, number of detected genes, and DESeq2 size factor for each quadriceps sample (n = 4/group; animals numbered 1–4 within group). **(B)** Pearson sample-to-sample correlation calculated using the 1,000 most variable genes after variance-stabilizing transformation performed blind to group, with hierarchical clustering. Annotation colors indicate experimental group. **(C)** Principal-component analysis of variance-stabilized counts using the 500 most variable genes and percentage of total variance explained by each principal component. Dashed lines indicate 80% data ellipses and numbers identify individual animals. **(D)** UpSet plot showing overlap among differentially expressed genes in the three pairwise comparisons. Differential expression was defined as DESeq2 FDR < 0.05 and |ashr-shrunken log2 fold change| > 1. **(E)** Ten genes with the largest positive and negative loadings on PC1, PC2, and PC3.

**Figure S5.**
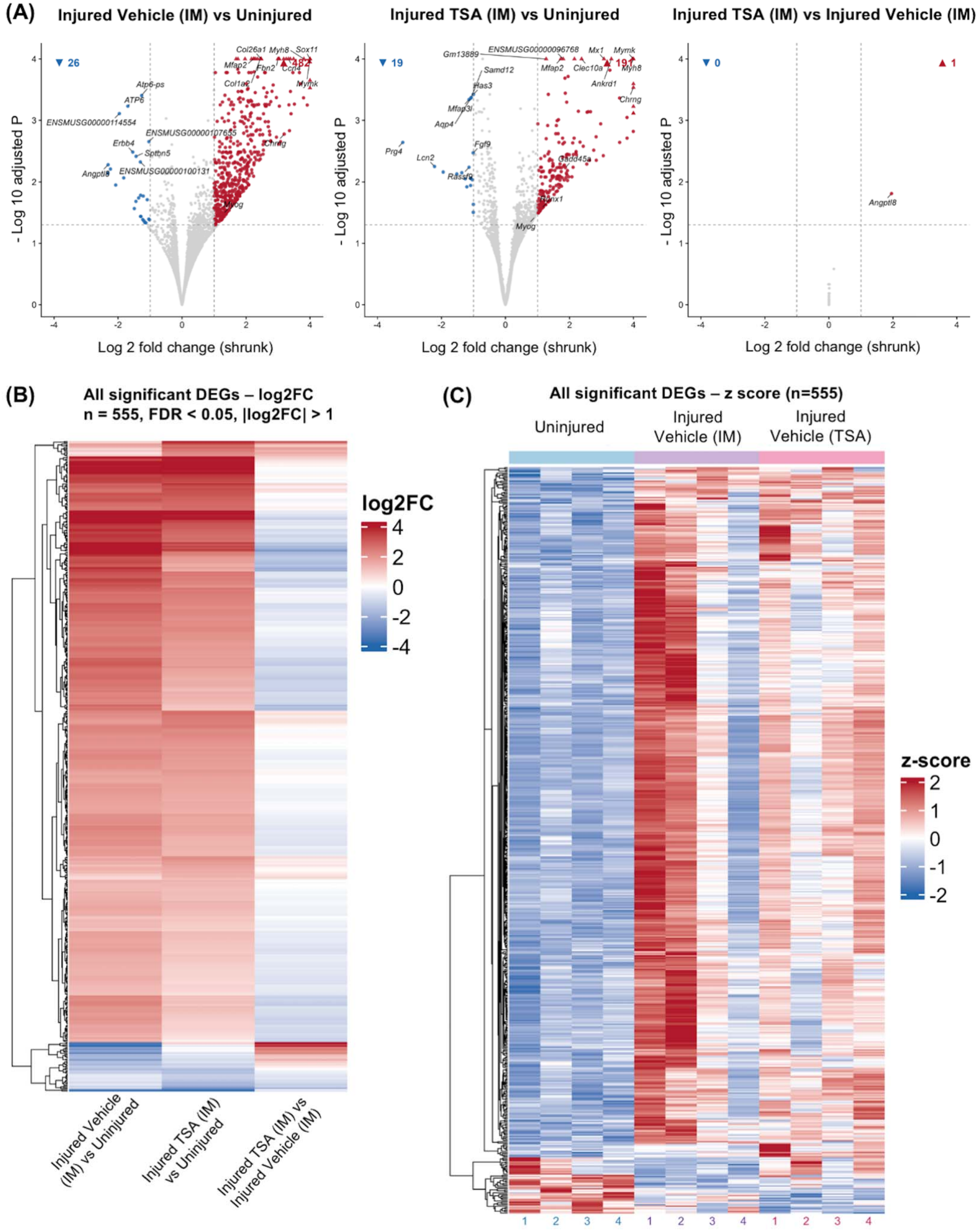
Differentially expressed genes in quadriceps muscle. **(A)** Volcano plots for Injured Vehicle versus Uninjured, Injured TSA versus Uninjured, and Injured TSA versus Injured Vehicle comparisons. Each point represents one gene. Red and blue points indicate significantly increased and decreased genes, respectively (DESeq2 FDR < 0.05 and |ashr-shrunken log2 fold change| > 1). Genes beyond the plotting range are displayed as triangles and selected genes are labeled. **(B)** Shrunken log2 fold change for all 555 genes differentially expressed in at least one comparison, ordered by hierarchical clustering. **(C)** Expression of the same 555 genes in individual animals, shown as row z-scores of variance-stabilized counts (n = 4/group). Injury altered 508 genes in Injured Vehicle muscle and 210 genes in Injured TSA muscle relative to Uninjured. Angptl8 was the only gene meeting the prespecified differential-expression criteria in the direct Injured TSA versus Injured Vehicle comparison.

**Figure S6.**
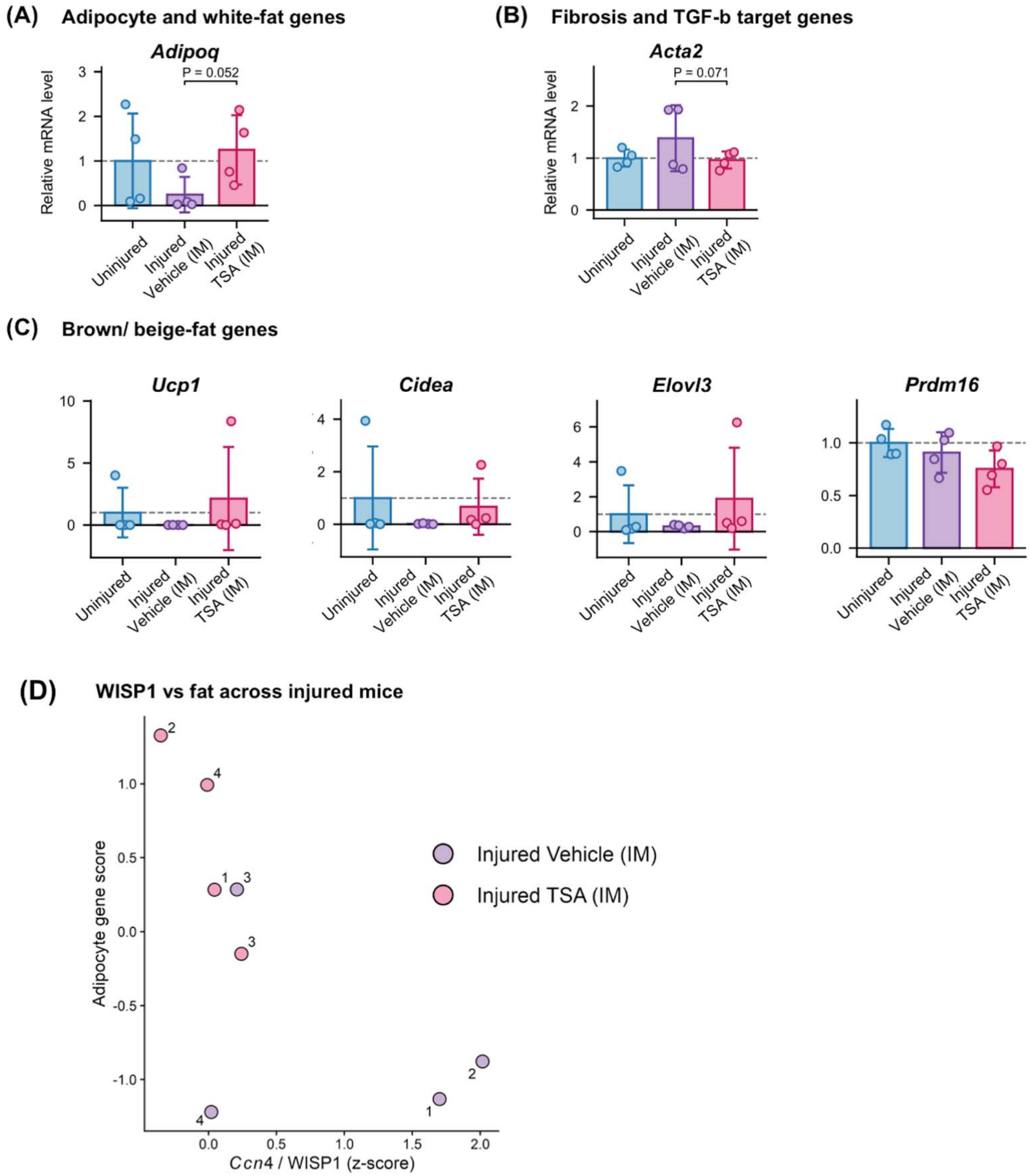
Additional adipocyte-, fibrosis-, and brown/beige-fat-associated transcripts. **(A)** Adipoq expression in quadriceps RNA-seq samples. **(B)** Acta2 expression. Expression is shown as DESeq2-normalized abundance relative to the Uninjured mean. Bars show mean ± SD and points represent individual animals (n = 4/group); brackets indicate unadjusted Injured TSA versus Injured Vehicle P values where shown. **(C)** Expression of selected brown/beige-fat-associated genes, including Ucp1, Cidea, Elovl3, and Prdm16. P values were not calculated for Ucp1, Cidea, or Elovl3 because of influential outlier samples. **(D)** Relationship between Ccn4/Wisp1 expression z-score and the adipocyte-program score across injured animals. Points are colored by treatment and labeled by animal number.

## Notes

### Competing Interest Statement

The authors have declared no competing interest.

## REFERENCES

1. Lohmander, L., Englund, P., Dahl, L. & Roos, E. The long-term consequence of anterior cruciate ligament and meniscus injuries: osteoarthritis. American Journal of Sports Medicine 35, 1756–69 (2007).

2. Oiestad, B. E., Engebresten, L., Storheim, K. & Risberg, M. A. Knee osteoarthritis after anterior cruciate ligament injury: a systematic review. American Journal of Sports Medicine 37, 1434–43 (2009).

3. Ajuied, A. et al. Anterior cruciate ligament injury and radiologic progression of knee osteoarthritis: a systematic review and meta-analysis. Am J Sports Med 42, 2242–52 (2014).

4. Hart, J. M., Pietrosimone, B., Hertel, J. & Ingersoll, C. D. Quadriceps activation following knee njuries : A systematic review. Journal of Athletic Training 45, 87–97 (2010).

5. Sonnery-Cottet, B. et al. Arthrogenic muscle inhibition after ACL reconstruction: a scoping review of the efficacy of interventions. British Journal of Sports Medicine 53, 289–298 (2019).

6. Palmieri-Smith, R. & Lepley, L. Quadriceps strength asymmetry following ACL reconstruction alters knee joint biomechanics and functional performance at time of return to activity. Am J Sports Med 43, (2016).

7. Pietrosimone, B. et al. Gait biomechanics in individuals meeting sufficient quadriceps strength cutoffs after anterior cruciate ligament reconstruction. Journal of Athletic Training 56, 960–966 (2021).

8. Noehren, B. et al. Cellular and Morphological Alterations in the Vastus Lateralis Muscle as the Result of ACL Injury and Reconstruction. Journal of Bone and Joint Surgery 98, 1541–1547 (2016).

9. Peck, Bailey D et al. Anterior Cruciate Ligament Tear Promotes Skeletal Muscle Myostatin Expression, Fibrogenic Cell Expansion, and a Decline in Muscle Quality. The American Journal of Sports Medicine 47, 1385–1395 (2019).

10. Thomas, N. T. et al. ACL injury reprograms quadriceps myonuclear epigenetic and transcriptional signatures in mice. Molecular Medicine 32, 178 (2026).

11. Keeble, A. R. et al. Cellular senescence links muscle atrophy and posttraumatic osteoarthritis after ACL injury. Function 7, e017–2026 (2026).

12. Isermann, P. & Lammerding, J. Nuclear mechanics and mechanotransduction in health and disease. Current Biology 23, R1113–R1121 (2013).

13. Ghosh, S., et al. Lamin A/C coordinates nuclear mechanics, chromatin architecture, and transcriptional homeostasis in skeletal muscle in vivo. bioRxiv (2026).

14. Moresi, V. et al. Myogenin and Class II HDACs Control Neurogenic Muscle Atrophy by Inducing E3 Ubiquitin Ligases. Cell 143, 35–45 (2010).

15. Dupre-Aucouturier, S., Castells, J., Freyssenet, D. & Desplanches, D. Trichostatin A, a histone deacetylase inhibitor, modulates unloaded-induced skeletal muscle atrophy. Journal of Applied Physiology 119, 342–351 (2015).

16. Hrustanovic, K., et al. Epigenetic rescue of disuse muscle atrophy by histone deacetylase inhibitor trichostatin A. bioRxiv (2026).

17. Mozzetta, C. et al. Fibroadipogenic progenitors mediate the ability of HDAC inhibitors to promote regeneration in dystrophic muscles of young, but not old Mdx mice. EMBO Molecular Medicine 5, 626– 639 (2013).

18. Saccone, V. et al. HDAC-regulated myomiRs control BAF60 variant exchange and direct the functional phenotype of fibro-adipogenic progenitors in dystrophic muscles. Genes &amp; Development 28, 841– 857

19. Liu, X. et al. Trichostatin A regulates fibro/adipogenic progenitor adipogenesis epigenetically and reduces rotator cuff muscle fatty infiltration. Journal of Orthopaedic Research 39, 1452–1462 (2021).

20. Timkovich, A. et al. Full and partial mid-substance ACL rupture using mechanical tibial displacement in male and female mice. Annals of Biomedical Engineering 51, 579–593 (2023).

21. Zeeland, E. M. Van et al. Structural, functional, and proteomic based sex differences in murine post-traumatic osteoarthritis development following mechanical anterior cruciate ligament injury. Osteoarthritis and Cartilage 33, 992–1006 (2025).

22. Thomas, A. C., Hubbard-Turner, T., Wikstrom, E. A. & Palmieri-Smith, R. M. Epidemiology of post-traumatic osteoarthritis. Journal of Athletic Training 52, 491–496 (2017).

23. Joe, A. W. B. et al. Muscle injury activates resident fibro/adipogenic progenitors that facilitate myogenesis. Nature Cell Biology 12, 153–163 (2010).

24. Uezumi, A., Fukada, S., Yamamoto, N., Takeda, S. & Tsuchida, K. Mesenchymal progenitors distinct from satellite cells contribute to ectopic fat cell formation in skeletal muscle. Nature Cell Biology 12, 143–152 (2010).

25. Wosczyna, M. N., Biswas, A. A., Cogswell, C. A. & Goldhamer, D. J. Multipotent progenitors resident in the skeletal muscle interstitium exhibit robust BMP-dependent osteogenic activity and mediate heterotopic ossification. Journal of Bone and Mineral Research 27, 1004–1017 (2012).

26. Lees-Shepard, J. B. et al. Activin-dependent signaling in fibro/adipogenic progenitors causes fibrodysplasia ossificans progressiva. Nature Communications 9, 471 (2018).

27. Yue, R., Shen, B. & Morrison, S. J. Clec11a/osteolectin is an osteogenic growth factor that promotes the maintenance of the adult skeleton. eLife 5, e18782 (2016).

28. Ono, M., Inkson, C. A., Kilts, T. M. & Young, M. F. WISP-1/CCN4 regulates osteogenesis by enhancing BMP-2 activity. Journal of Bone and Mineral Research 26, 193–208 (2011).

29. Uezumi, A. et al. Fibrosis and adipogenesis originate from a common mesenchymal progenitor in skeletal muscle. Journal of Cell Science 124, 3654–3664 (2011).

30. Gladstone, James N, Bishop, Julie Y, Lo, Ian K Y & Flatow, Evan L. Fatty Infiltration and Atrophy of the Rotator Cuff do not Improve after Rotator Cuff Repair and Correlate with Poor Functional Outcome. The American Journal of Sports Medicine 35, 719–728 (2007).

31. Addison, O., Marcus, R. L., LaStayo, P. C. & Ryan, A. S. Intermuscular Fat: A Review of the Consequences and Causes. International Journal of Endocrinology 2014, 309570 (2014).

32. Lieber, R. L. & Ward, S. R. Cellular Mechanisms of Tissue Fibrosis. 4. Structural and functional consequences of skeletal muscle fibrosis. American Journal of Physiology-Cell Physiology 305, C241–C252 (2013).

33. Van Melick, N. et al. Evidence-based clinical practice update: practice guidelines for anterior cruciate ligament rehabilitation based on a systematic review and multidisciplinary consensus. British Journal of Sports Medicine 50, 1506–15 (2016).

34. Adams, D., Logerstedt, D. S., Hunter-Giordano, A., Axe, M. J. & Snyder-Mackler, L. Current concepts for anterior cruciate ligament reconstruction: a criterion-based rehabilitation progression. Journal of Orthopaedic & Sports Physical Therapy 42, 601–614 (2012).

35. Griffin, T. M. & Guilak, F. The role of mechanical loading in the onset and progression of osteoarthritis. Exercise and Sports Sciences Reviews 33, 195–200 (2005).

36. van der Kraan, P. M. & van den Berg, W. B. Osteophytes: relevance and biology. Osteoarthritis and Cartilage 15, 237–244 (2007).

37. van den Bosch, M. H., et al. WISP1/CCN4 aggravates cartilage degeneration in experimental osteoarthritis. Osteoarthritis and Cartilage 25, 1900–1911 (2017).

38. Khan, N. M. & Haqqi, T. M. Epigenetics in osteoarthritis: Potential of HDAC inhibitors as therapeutics. Pharmacological Research 128, 73–79 (2018).

39. Mercuri, E. et al. Safety and efficacy of givinostat in boys with Duchenne muscular dystrophy (EPIDYS): a multicentre, randomised, double-blind, placebo-controlled, phase 3 trial. The Lancet Neurology 23, 393–403 (2024).

